# Shared and driver-determined transcriptional programs classify uterine fibroid subtypes without genotyping

**DOI:** 10.64898/2026.12.02.770874

**Authors:** Tyler J. Carpenter, David W. Chesla, Marie Adams, Hui Shen, Kin Lau, Jose M. Teixeira

**Affiliations:** Department of Obstetrics, Gynecology and Reproductive Biology, College of Human Medicine, Michigan State University, Grand Rapids, MI 49503, USA; Corewell Health Accelerator of Research Excellence, Corewell Health System, Grand Rapids, MI 49503, USA; Genomics Core Facility, Van Andel Institute, Grand Rapids, MI 49503, USA; Department of Epigenetics, Van Andel Institute, Grand Rapids, Michigan, USA; Bioinformatics and Biostatistics Core Facility, Van Andel Institute, Grand Rapids, MI 49503, USA

## Abstract

Uterine fibroids, the most common benign tumors of the myometrium, arise from largely mutually exclusive driver events, most often *MED12* mutation or overexpression of *HMGA2* or *HMGA1*. How these drivers converge on a common phenotype, and what distinguishes them, has not been well defined. We performed RNA sequencing of fibroids, patient-matched myometrium and myometrium from women without fibroids in a large hysterectomy cohort. Fibroids of all three molecular subtypes shared a common transcriptional profile marked by proliferation and extracellular matrix pathways and suppressed TNF-α/NF-κB signaling, whereas fibroid-associated myometrium closely resembled normal myometrium. Beyond this shared profile, *MED12*-mutant and *HMGA2* fibroids each had a distinct program: co-expression network analysis identified a *MED12*-mutant program with depletion of mast-cell genes and an *HMGA2* program containing *HMGA2* and *PLAG1*. These programs classified fibroids accurately even without the driver genes, and selected signature associations were observed in independent public datasets. Two *MED12*-mutant fibroids that also expressed high levels of *HMGA2* retained the *MED12*-mutant program. These findings define shared and subtype-specific features of uterine fibroids and provide a candidate framework for expression-based subtype assignment.

## Introduction

Uterine fibroids (or uterine leiomyomas) are benign tumors of the myometrium composed of smooth muscle and abundant extracellular matrix (ECM) (1–4). The incidence of these fibroids has been estimated to be between 25-89% of reproductive age women, and African-American women are 2-3 times more likely than Caucasian women to develop symptomatic fibroids (1, 5–8). Approximately 25% of women with fibroids have clinically significant symptoms, including heavy and prolonged menstrual bleeding, anemia (secondary to excessive menstrual blood loss), pelvic pain and pressure, painful menses, urinary incontinence, constipation, lower back pain, sexual dysfunction, infertility, recurrent pregnancy loss, and compression of adjacent pelvic organs by larger uterine fibroids (9–12). Current medical treatment options, including gonadotropin releasing hormone agonists, progestins, and oral contraceptives, can relieve some of these symptoms but cannot be used long-term, have variable side effect profiles, and may not consistently relieve symptoms or prevent disease recurrence (13). Surgical removal (myomectomy) of fibroids generally also does not prevent the development of additional fibroids. Given the substantial morbidities associated with fibroids and the absence of long-term therapeutic alternatives, hysterectomy is the only viable option for many women. Because of this, uterine fibroids are the leading indication for gynecologic surgery in the United States, accounting for approximately 60,000 myomectomies and nearly half of the roughly 600,000 hysterectomies performed each year. (14, 15). The total costs, including lost productivity, related to surgical and non-surgical fibroid treatment are estimated to between 6 and $35 billion in the US annually (16).

Despite the substantial healthcare burden imposed on women with symptomatic fibroids, their etiology and pathophysiology remain poorly understood. Several predisposing factors, such as hormonal status, age, parity, ethnicity and family history, are among the most widely recognized (4, 17, 18), but direct evidence suggesting a mechanism for the etiology of the disease has been difficult to establish. This gap in knowledge regarding fibroid biology has contributed to the lack of progress in devising safe, effective, non-hormonal long-term therapeutic approaches for women who suffer from the disease that do not rob them of their fertility. Additionally, there are also no prevention strategies available for women with fibroids, which could be an option for women who after choosing myomectomy, for example, want to reduce their risk of developing more symptomatic fibroids.

Most fibroids can be classified into three molecular subtypes (MED12F, HMGA1F, and HMGA2F) based on whether the Mediator complex subunit 12 (*MED12*) gene is mutated (19, 20), or whether High Mobility Group AT-Hook genes 1 or 2 (*HMGA1* or *HMGA2*) genes are over-expressed (21–24). *MED12* is located on the X chromosome and encodes a highly conserved 250-kDa protein subunit of the Mediator RNA polymerase II pre-initiation complex. *MED12* mutations in fibroids are in the expressed allele, in-frame, and largely centered around exon 2 (out of 45 exons), most of which are point mutations in the Gly-44 codon, suggesting a dominant gain-of-function allele (25). The HMGA1/2 proteins are non-histone, chromatin-binding proteins that regulate transcription by influencing DNA conformation and, in the process, accessibility of DNA-binding proteins during development. They are not normally expressed in most adult tissues, except in stem cells and some cancers, and are thus considered oncogenic (26, 27). These three major subtypes are believed to be mutually exclusive, yet they disrupt mechanisms that converge downstream to produce clonal fibroids that appear grossly and histologically similar.

We have collected myometrial and fibroid tissue samples from hysterectomy specimens and compared their transcriptomic and epigenomic profiles to better understand of the underlying mechanisms driving fibroid development and growth (28–33). In this study, we have derived transcriptomic signatures for each of the three major molecular subtypes. We then described the pathways the subtypes share and those that set them apart, comparing the subtypes with each other, with patient-matched myometrium (MyoF), and with myometrium from women without evidence of fibroids (MyoN). Finally, we used these signatures to test whether fibroids that had not previously been subtyped, or that showed mixed features, could be assigned to one of the three major subtypes and assessed their ability to determine fibroid subtypes from other studies. These findings shed new light on fibroid biology and identify candidate pathways for further investigation as therapeutic targets.

## Results

### *Fibroids, but not fibroid-associated myometrium, are transcriptionally distinct* from normal myometrium

RNA-seq data from tissue samples obtained from hysterectomy patients— classified as MyoN (non-diseased myometrium), MyoF (fibroid-associated myometrium), or fibroids—were subjected to principal component analysis (PCA) of the 10,000 most variable genes, after excluding samples with endometrial contamination (Supplemental Figure 1A) and correcting for sequencing batch (Supplemental Figure 1B), to reduce dimensionality, visualize linear variance, and assess clustering dynamics. Fibroids formed a distinct cluster separate from both MyoF and MyoN, with no overlap in their respective 95% confidence regions (Figure 1A). However, this separation was not observed when fibroids were categorized by molecular subtype (Figure 1B). The MED12F and HMGA2F subtypes exhibited the greatest separation along principal component 1 from MyoF and MyoN, with no overlap in their 95% confidence regions, indicating the most divergent transcriptomic profiles relative to myometrial tissues. In contrast, the HMGA1F subtype demonstrated the closest proximity to MyoF and MyoN along principal component 1, with partial overlap across MyoF and MyoN, as well as MED12F and HMGA2F subtypes, suggesting a more conserved transcriptomic signature for this subtype. The HMGA2F subtype displayed substantial overlap with both MED12F and HMGA1F subtypes. MyoN and MyoF clustered together with overlap in both principal components. In the UMAP embedding, MED12F fibroids formed a separate cluster, whereas HMGA2F and HMGA1F fibroids formed a shared cluster, with HMGA1F fibroids at its edge nearest myometrium (Figure 1C). MyoN and MyoF samples remained co-clustered in the UMAP. This structure did not depend on the UMAP settings: across 36 combinations of neighbors, minimum distance and number of principal components, 94–96% of each sample’s nearest neighbors belonged to its own group (Supplemental Table 11). Differential expression analyses were subsequently performed to compare the transcriptomes of all fibroids with those of MyoF and MyoN, as well as to compare MyoF with MyoN. Nearly all differentially expressed genes (DEGs; false discovery rate <0.05, |log₂ fold change| >1, average log₂ counts per million >1, all gene biotypes; Table S2) distinguished fibroids from myometrium rather than MyoF from MyoN (Figure 1D and 1E). Only 45 genes differed between MyoF and MyoN (31 upregulated and 14 downregulated), 3.5% of the 1,288 DEGs across the three comparisons, and 35 of these also changed in the same direction in at least one fibroid comparison, leaving 10 specific to MyoF versus MyoN. This number depends on the thresholds: at FDR < 0.05 alone, 2,141 genes differed between MyoF and MyoN, but the changes were small (interquartile range of log₂ fold changes 0.11, versus 0.44 for fibroids versus MyoN; 0.6% of genes with |log₂ fold change| > 1; Supplemental Table 11). By comparison, fibroids differed from MyoN by 1,064 DEGs (639 upregulated, 425 downregulated) and from MyoF by 1,042 (568 upregulated, 474 downregulated). These combined-fibroid contrasts weight MED12F, HMGA2F and HMGA1F equally; weighting the subtypes by sample size or pooling all fibroids gave 1,214–1,246 DEGs with highly correlated fold changes (ρ = 0.94–0.96; Supplemental Table 11). Additionally, 79% (828 of 1,042) of the DEGs identified in the fibroid versus MyoF comparison were also present in the fibroid versus MyoN comparison. The Fibroid vs MyoF analysis yielded a marginally lower total number of DEGs than the Fibroid vs MyoN analysis (1,042 vs 1,064 DEGs). Therefore, subsequent analyses of fibroid molecular subtypes used MyoN as the comparator to maximize differential contrast, given the substantial overlap between the DEGs in the fibroid-versus-MyoN and fibroid-versus-MyoF comparisons.

**Figure 1.**
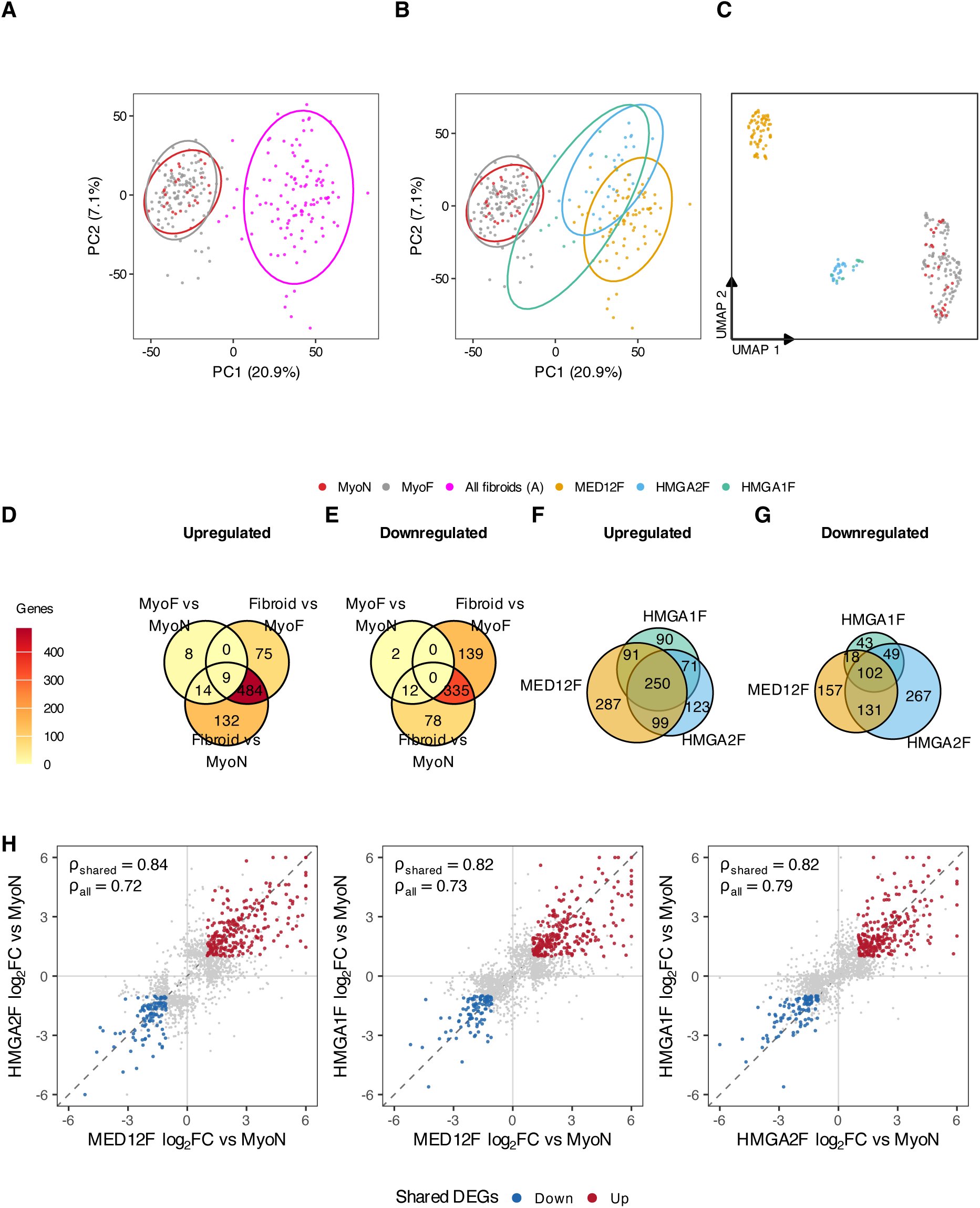
Transcriptomic relationships among myometrium and fibroid molecular subtypes. (A, B) Principal component analysis of the 10,000 most variable genes (variance-stabilized expression corrected for sequencing batch; Supplemental Figure 1B) in MyoN (n = 26), MyoF (n = 122) and fibroid (n = 113) samples, colored by tissue type (A) or by fibroid molecular subtype (B; MED12F n = 76, HMGA2F n = 27, HMGA1F n = 10). Ellipses are 95% data ellipses (multivariate t distribution) describing the spread of samples in each group, not confidence regions for group means. (C) UMAP embedding computed from the first 20 principal components, colored as in B; distances in the embedding are descriptive, not quantitative. (D, E) Venn diagrams of upregulated (D) and downregulated (E) DEGs in Fibroid vs MyoF, Fibroid vs MyoN and MyoF vs MyoN (all gene biotypes); Fibroid denotes the combined-fibroid contrast, which assigns equal weight to MED12F, HMGA2F and HMGA1F rather than pooling all fibroids; region shading indicates the number of genes (one scale for D and E). (F, G) Area-proportional Euler diagrams of upregulated (F) and downregulated (G) protein-coding DEGs in MED12F, HMGA2F and HMGA1F, each compared with MyoN; genes in a region unique to one subtype are unique to that subtype’s thresholded list and were not necessarily different in direct comparisons between subtypes (Supplemental Figure 2). (H) Pairwise comparison of log₂ fold changes versus MyoN between subtypes. Colored points are the 352 protein-coding DEGs shared by all three subtypes (red, upregulated; blue, downregulated); gray points are the remaining 1,400 protein-coding DEGs found in at least one subtype. The dashed line indicates equal fold change; ρ, Spearman correlation for the shared genes (ρshared, n = 352) and for all 1,752 protein-coding DEGs (ρall). DEGs were defined as FDR <0.05, |log₂ fold change| >1 and average log₂ counts per million >1 (DESeq2 adjusting for sequencing batch; shrunken fold changes). MyoN, myometrium from women without fibroids; MyoF, patient-matched myometrium from women with fibroids.

### *Fibroid subtypes share a common gene expression program as well as subtype-restricted changes*

Approximately 31% or 352 of the 1,135 protein coding and directionally concordant DEGs (FDR < 0.05, |log₂ fold change| > 1, average log₂ CPM > 1; Supplemental Table 2) from the MED12F comparison with MyoN are shared with both the HMGA1F and HMGA2F comparisons (Figure 1F and 1G) and 39% or 444 were unique to MED12F. Similarly, 32% of 1,092 HMGA2F DEGs and 49% of the 714 HMGA1F DEGs are shared in all three comparisons. There are 390 or 36% of DEGs in the HMGA2F comparison with MyoN that are unique to HMGA2F and 133 or 19% of the DEGs in the HMGA1F comparison with MyoN are unique to HMGA1F; a further 120 DEGs, including *PLAG1*, *GPR22* and *GRPR*, were shared by HMGA2F and HMGA1F only. Because these unique sets are defined by thresholded lists, 63%, 53% and 46% of the MED12F-, HMGA2F– and HMGA1F-unique genes were also significant in the same direction in direct comparisons with both other subtypes (Supplemental Table 11). The 352 shared DEGs changed by similar magnitudes in all three subtypes (Spearman ρ = 0.82–0.84; Figure 1H), compared with ρ = 0.72–0.79 for all protein-coding DEGs from any subtype. Across all 1,752 protein-coding DEGs, 87–88% changed in the same direction in each pairwise comparison. Regression slopes for the shared genes ranged from 0.78 to 0.88, indicating broadly similar effect sizes, with somewhat smaller changes in HMGA1F (slope of 0.78 relative to both MED12F and HMGA2F).

### Differential expression is robust to patient structure, covariates and individual patients

Differential expression results were robust to modeling within-patient correlation. Fold changes from a linear mixed model with patient as a random effect (dream) were highly concordant with DESeq2 (Spearman ρ = 0.94–0.97 for each subtype versus MyoN; Jaccard index of significant genes 0.73–0.83; Supplemental Figure 1C), and including patient as a random effect retained 98–100 of the 100 most significant genes in each contrast compared with the same model without the patient term. Results were also not driven by individual patients: in leave-one-patient-out analyses (179 refits), all of the 200 most significant DEGs in each subtype-versus-MyoN comparison remained significant in the same direction in at least 99.4% of refits, and removing any single patient changed at most 1.5% of these genes (Supplemental Figure 1D; Supplemental Table 3). In a paired analysis of fibroids versus patient-matched MyoF, fold changes were concordant with the unpaired model for MED12F and HMGA2F (ρ = 0.97 and 0.93; all of the 100 most significant genes retained); concordance was lower for HMGA1F (ρ = 0.82; 96% retained), reflecting its smaller sample size (n = 8 in the paired model; Supplemental Figure 1E). MyoN donors were younger than women with fibroids (median age 36 vs 44 years; 26 and 150 patients; Wilcoxon rank-sum P = 8 × 10⁻⁷), but adjustment for age, race or both had minimal effect (ρ ≥ 0.97; at least 98 of the 100 most significant genes retained; Supplemental Figure 1E; Supplemental Table 3).

Endothelial content (mean z-score of eight endothelial marker genes) was lower in MED12F and HMGA2F fibroids than in myometrium (median −0.60 and −0.63 vs 0.44; FDR < 10⁻¹⁰) but not in HMGA1F fibroids (Supplemental Figure 1F; Supplemental Table 3). Adjusting for it reduced the number of significant genes for MED12F and HMGA2F (Jaccard index 0.65 and 0.62) but retained at least 99 of the 100 most significant genes in every subtype (ρ = 0.91–0.98; Supplemental Figure 1E; Supplemental Table 3). Varying the endometrial-contamination cutoff between 2.5 and 3.5 median absolute deviations, or also removing the two borderline MED12F fibroids, changed the DEG sets little (Jaccard index ≥ 0.96 for every subtype and combined-fibroid contrast; Supplemental Table 11), and the contamination score was not associated with age, race or sequencing platform, or, in the subsets with available data, with BMI, smoking or parity (Supplemental Table 11). Including the eight NRF2-activated fibroids excluded post hoc (Methods) left the MED12F, HMGA2F and combined-fibroid results essentially unchanged (Jaccard index 0.82–0.98; ρ ≥ 0.98) but altered the HMGA1F results (Jaccard index 0.57; ρ = 0.89), as expected for a group that would grow from 10 to 17 fibroids (Supplemental Table 11).

### Shared and subtype-restricted genes and pathways

To identify representative shared and subtype-restricted genes, we selected protein-coding DEGs from each Euler region (Figure 1F–G) that changed consistently across fibroids (at least 75% of fibroids of each relevant subtype beyond the myometrial median; Methods) and displayed those with the largest changes (Figure 2A). Across all four gene sets, MyoF showed expression patterns similar to MyoN. Of the 15 common genes, 11 were upregulated in all three subtypes, including the chromatin regulator SATB2, the kynurenine-pathway enzyme *TDO2*, the chitinase-like protein CHI3L1 and the neuronal genes DCX, KIF1A, CACNA1E, SYT13 and UNC5D; *ADH1B*, *PON3*, CLDN10 and CYP4B1 were downregulated. *HMGA2* itself was also a common DEG, with by far the largest increase in HMGA2F and moderate increases in MED12F and HMGA1F. MED12F-unique genes were predominantly upregulated (GMNC, LY6H, NKD2, LAMP5, EGFL6, GLIS1, HECW1, *HOPX* and LUZP2), with *CTSG* downregulated. *PLAG1*, *GPR22* and *GRPR*, previously reported *HMGA2*-subtype markers (20), were increased in both HMGA2F and HMGA1F fibroids and were therefore not unique to HMGA2F (Figure 1F; Supplemental Table 2). The HMGA2F-unique genes shown were all decreased (*C3*, C7, ALDOC, TENM3, CECR2, WIPF3, ZFHX4, PKIA, MCHR1 and SORCS1). HMGA1F-unique genes were mostly gained (*SIPA1L2*, SPRED3, HGF, GFRA2, STOX1 and SYTL5), with CCDC141, TTN, PLCL1 and SCARA5 lost. Of the 30 unique genes shown, 29 were also significant in the same direction in direct comparisons with each of the other two subtypes (Figure 2A, Direct test; Supplemental Figure 2A–D), confirming that they distinguish the subtypes from one another and not only from myometrium.

**Figure 2.**
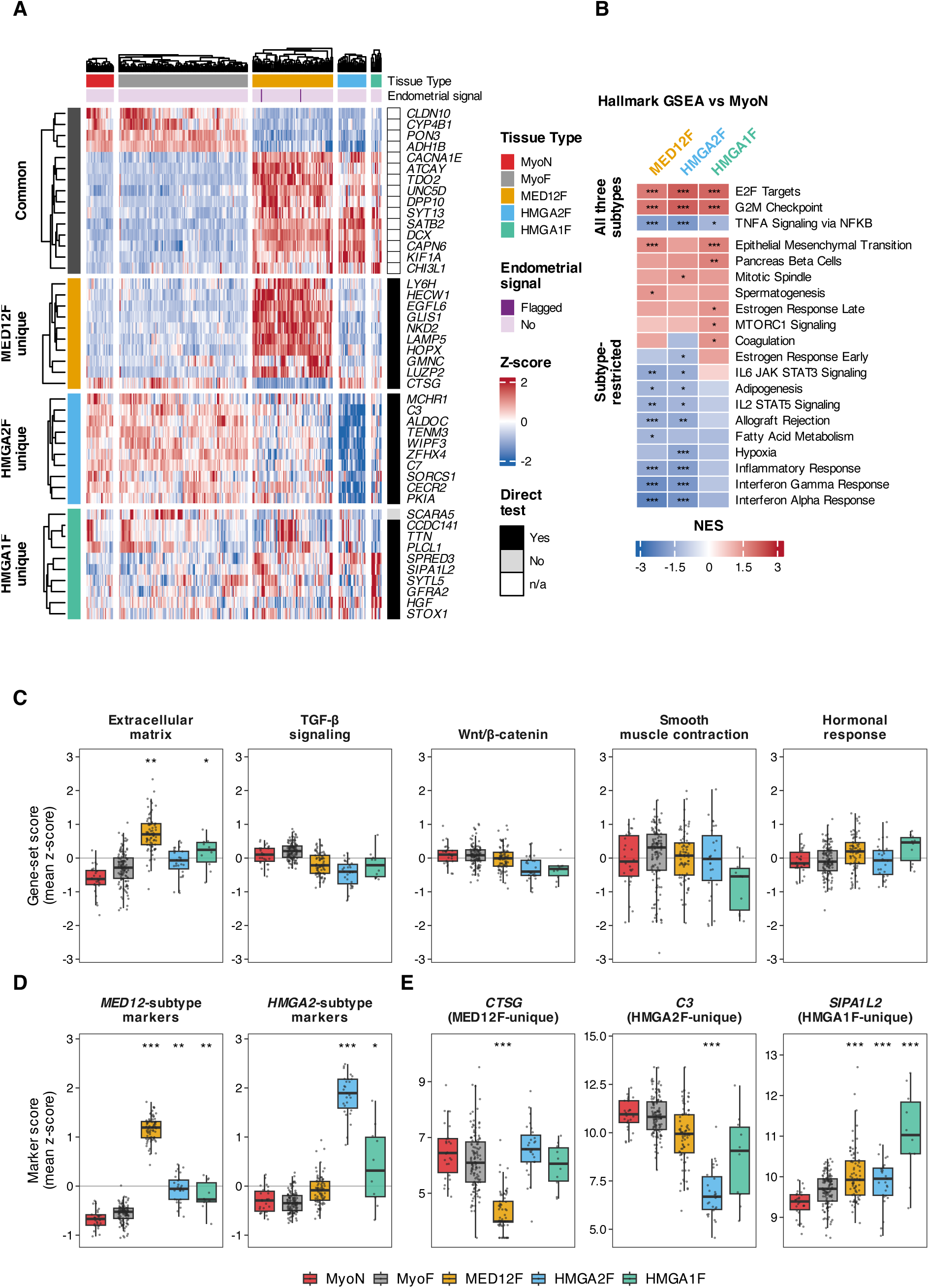
Shared and subtype-restricted gene expression and pathways in fibroid subtypes. (A) Representative protein-coding DEGs from each Euler region (Figure 1F– G): genes common to all three subtypes and genes unique to MED12F, HMGA2F or HMGA1F, selected for consistent change across fibroids (Methods). Rows show row-scaled (z-score), batch-corrected variance-stabilized expression; columns are grouped by tissue type and rows by gene set, with samples and genes ordered by hierarchical clustering within each group. Top bars, tissue type and samples with an elevated endometrial epithelial score (Supplemental Figure 1A); right bar, unique genes also significant in the same direction in direct comparisons with both other subtypes; white, not applicable (common genes). (B) Gene set enrichment analysis (GSEA) of MSigDB Hallmark gene sets for each subtype versus MyoN, with genes ranked by shrunken log₂ fold change. Shown are sets with FDR < 0.05 in at least one subtype, divided into sets significant in the same direction in all three subtypes and subtype-restricted sets; color, normalized enrichment score (NES). (C) Per-sample scores for five curated fibroid-relevant gene sets (mean z-score of batch-corrected expression). (D) Per-sample scores for published *MED12*– and *HMGA2*-subtype marker genes ((20); *HMGA2* and *WIF1* excluded). (E) Expression of representative unique genes (batch-corrected variance-stabilized expression, log₂ scale). Boxes show the median and interquartile range, whiskers extend to 1.5 times the interquartile range, and points are individual samples. Stars: B–D, GSEA FDR versus MyoN (in C and D, not a test of the plotted per-sample scores); E, DESeq2 FDR versus MyoN; * FDR < 0.05, ** < 0.01, *** < 0.001. n = 26 MyoN, 122 MyoF, 76 MED12F, 27 HMGA2F and 10 HMGA1F.

Gene set enrichment analysis identified both shared and subtype-restricted pathways (Figure 2B; Supplemental Table 5). Proliferation programs (E2F targets and G2M checkpoint) were enriched and TNFα signaling via NF-κB was depleted in all three subtypes. Epithelial–mesenchymal transition was enriched in MED12F and HMGA1F. Immune and inflammatory gene sets (interferon-γ and interferon-α responses, inflammatory response, allograft rejection, IL-2/STAT5 and IL-6/JAK/STAT3 signaling) were depleted in MED12F and HMGA2F but not in HMGA1F, whereas HMGA1F showed modest enrichment of MTORC1 signaling, coagulation and late estrogen response gene sets. Of the five curated fibroid-relevant gene sets (Supplemental Table 4), only the extracellular-matrix set was significantly enriched, in MED12F and HMGA1F (Figure 2C); TGF-β, Wnt/β-catenin, smooth muscle contraction and hormonal-response sets did not differ significantly from MyoN in any subtype by GSEA. Because several curated sets were small (3–12 genes), per-sample scores were also tested directly (Wilcoxon and patient mixed models); these tests agreed with GSEA or were significant where GSEA was not (10 of 21 comparisons), never the reverse, so the GSEA results are the conservative estimate (Supplemental Table 11). The immune Hallmark sets depleted in MED12F and HMGA2F were not explained by immune-cell content: leukocyte genes made up 0–28% of their leading edges, and every depletion remained significant after adjusting for a leukocyte score (P ≤ 2 × 10⁻⁶) and when only non-leukocyte leading-edge genes were scored (Supplemental Table 11). Functional enrichment of the common and unique gene sets and transcription factor activity inference largely reflected shared programs, notably proliferation-associated regulators (*FOXM1*, *E2F1*, *MYBL2* and *TFDP1*) active in all three subtypes (Supplemental Figure 3A–B; Supplemental Table 5).

As a positive control for subtype assignment, we scored published subtype marker genes ((20); Methods). As expected, the *MED12*-subtype markers scored highest in MED12F fibroids and the *HMGA2*-subtype markers scored highest in HMGA2F fibroids (Figure 2D). In GSEA against MyoN, the *HMGA2*-subtype markers were enriched in HMGA2F fibroids and, less strongly, in HMGA1F fibroids (Supplemental Table 5), consistent with the shared increase in *PLAG1*, *GPR22* and *GRPR*. The *MED12*-subtype markers were enriched in all three subtypes, although their scores in HMGA2F and HMGA1F fibroids were lower than in MED12F fibroids (Figure 2D; Supplemental Table 5). Representative unique genes illustrate these subtype-restricted changes in individual fibroids (Figure 2E): *CTSG* was reduced only in MED12F, *C3* was reduced only in HMGA2F, and *SIPA1L2* was increased most in HMGA1F.

### MED12F and HMGA2F signatures form coordinated co-expression programs

Because the gene sets in Figures 1 and 2 are defined by differential-expression thresholds, we asked whether the subtype signatures also emerge without them, using weighted gene co-expression network analysis of the 5,000 most variable genes. Eight modules had eigengenes that correlated with at least one tissue group at |r| ≥ 0.5 (Figure 3A; Supplemental Table 6), including modules associated with HMGA2F, MED12F and mast cells (Figure 3B–D). The turquoise module (1,230 genes; top GO term, chemical synaptic transmission) was specific to MED12F (r = 0.86; Figure 3C), and the magenta (collagen fibril organization), yellow (cell cycle) and pink modules were also highest in MED12F. The green module (155 genes) was specific to HMGA2F (r = 0.75; Figure 3B) and contained *HMGA2* itself together with *PLAG1*, *PAPPA2*, *GPR22* and *GRPR* (module membership 0.58–0.82), linking the HMGA2F markers of Figure 2 into a single co-expressed program; this program was also elevated in the five PLAG1F fibroids (Supplemental Figure 3C), consistent with *PLAG1* acting downstream of *HMGA2*. Although *PLAG1*, *GPR22* and *GRPR* were also increased in HMGA1F fibroids, the green module as a whole was not (r = 0.15). The lightcyan module (69 genes) was depleted in MED12F (r = −0.80; Figure 3D) and consisted of mast-cell genes, including *HDC*, *CPA3*, *TPSAB1*, *TPSB2*, *MS4A2*, *HPGDS*, *KIT* and *CTSG* (module membership 0.76–0.95; top GO term, mast cell activation), suggesting that the MED12F-specific loss of *CTSG* (Figure 2E) is consistent with lower mast-cell content in MED12F fibroids. The blue module (r = 0.72 with MyoF) captured a myometrial program reduced in MED12F and HMGA2F. No module was specific to HMGA1F, consistent with its small sample size. The programs were not explained by tissue composition. Regressing out marker scores for immune cells (leukocytes, macrophages and T cells), endothelium and erythrocytes left subtype separation largely intact (AUC before and after adjustment: MED12F turquoise program 0.998 and 0.94; HMGA2F green program 0.97 and 0.97; common program 1.00 and 0.91), as did regressing out smooth muscle and fibroblast scores (0.99, 0.92 and 1.00; Supplemental Table 11). Only adjustments that included the mast-cell score reduced the MED12F program (AUC 0.56–0.61), because mast-cell depletion is itself a defining feature of MED12F fibroids (Figure 3D) and is therefore inseparable from the subtype in this analysis. These modules did not depend on the tissue-protected batch correction: rebuilding the network from data corrected for platform alone recovered the turquoise, green, lightcyan and blue modules (Jaccard index 0.84–0.96), the four modules were strongly preserved between platforms and between random halves of the patients (Zsummary 21–53), and their correlations with tissue groups were similar within each platform analyzed separately (Supplemental Table 11).

**Figure 3.**
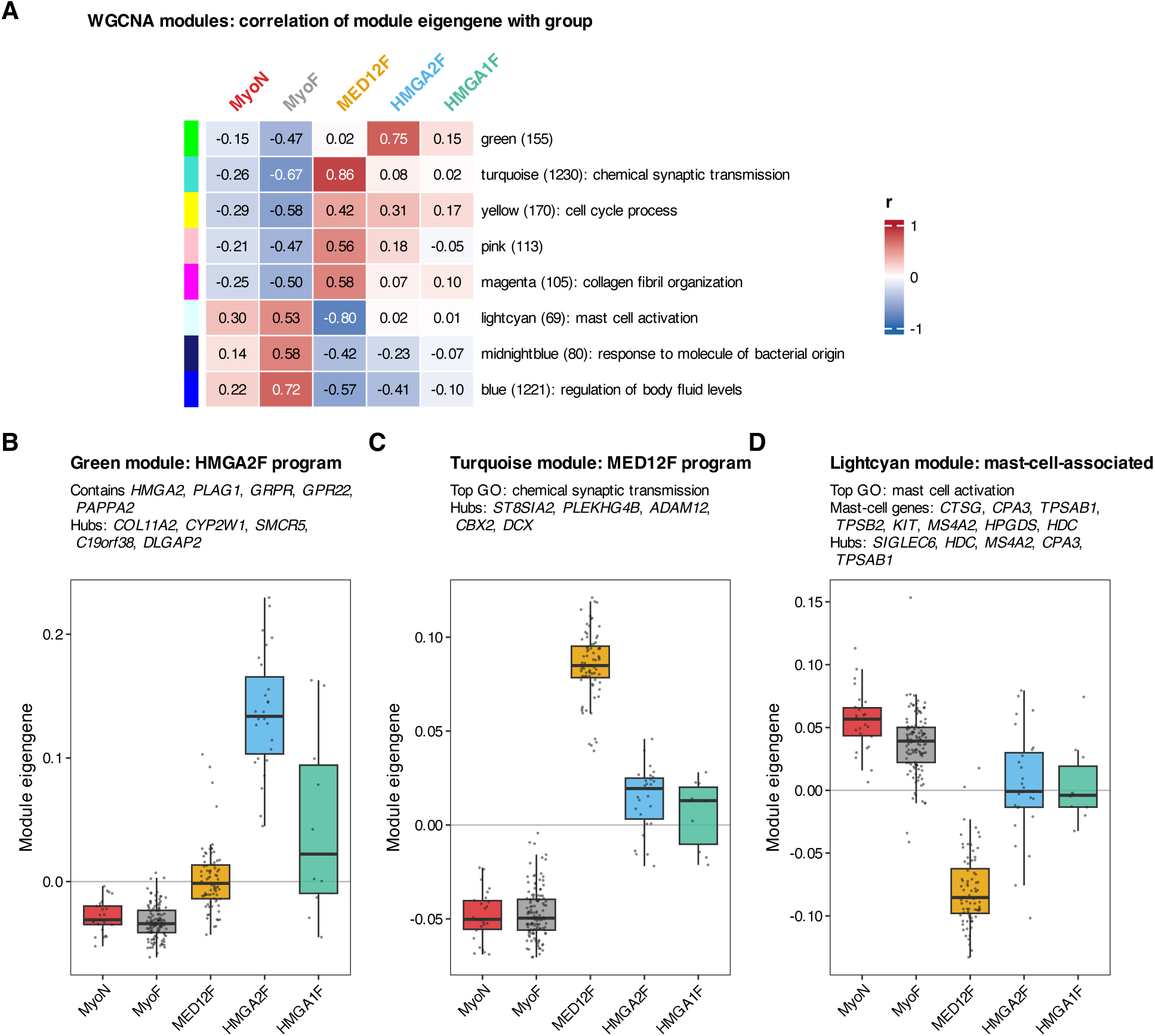
MED12F and HMGA2F signatures form coordinated co-expression programs. (A) Weighted gene co-expression network analysis (WGCNA) of the 5,000 most variable genes (batch-corrected, variance-stabilized expression; network built from all 299 samples, including 5 PLAG1F and 33 OtherF fibroids). Shown are modules whose eigengene correlated with at least one tissue group at |r| ≥ 0.5 (Pearson correlation of the module eigengene with group membership); rows give module size and top GO Biological Process term. (B–D) Module eigengenes by tissue group for the green (HMGA2F-associated; B), turquoise (MED12F-associated; C) and lightcyan (mast-cell-associated, lower in MED12F fibroids; D) modules. Subtitles give the top GO term, selected member genes and the five hub genes (highest module membership). Boxes show the median and interquartile range, whiskers extend to 1.5 times the interquartile range, and points are individual samples. n = 26 MyoN, 122 MyoF, 76 MED12F, 27 HMGA2F and 10 HMGA1F.

### Subtype signatures classify fibroids without genotype information

We next asked whether the subtype signatures can assign fibroids without genotype information. A three-class elastic-net classifier trained on the 5,000 most variable genes classified 112 of 113 fibroids correctly in patient-grouped nested cross-validation (balanced accuracy 0.996; multiclass AUC 1.00), and performance was unchanged after *HMGA2*, *HMGA1*, *PLAG1* and *MED12* were removed from the features (Figure 4A). Thus, the classifier retained its performance when the driver genes were removed from its features. The one error in the all-gene model was MP355F, one of the two *HMGA2*-high MED12F fibroids described below, which was assigned to HMGA2F by a narrow margin (probability 0.39 vs 0.38 for MED12F). Panels of 10 or 20 genes classified all fibroids correctly, and five genes reached a balanced accuracy of 0.93 without the driver genes and 0.88 with them. Performance did not depend on gene selection outside the training folds or on sequencing platform: with gene selection and normalization repeated inside each training fold, balanced accuracy was 0.95–1.00 with or without the driver genes and with platform-centered data; across 20 repeated subtype-stratified patient splits it was 0.96–1.00 (median 1.00); a classifier trained on NovaSeq fibroids classified NextSeq fibroids with balanced accuracy 1.00; and patient-block label permutations gave a mean of 0.33 (maximum 0.48; P = 0.01; Supplemental Table 11). Because HMGA2F and HMGA1F fibroids were sequenced mostly on one platform (24 of 27 and 9 of 10), only this direction of cross-platform testing was possible. We then applied independent one-vs-rest models for each subtype and for MyoF to the 33 fibroids without a subtype assignment (OtherF; Figure 4B; Supplemental Table 7) and graded each call by model confidence, elevation of the corresponding driver gene and agreement with the three-class classifier (Figure 4C). The two fibroids reassigned from MED12F because their *MED12* mutation could not be confirmed (HF008F and MP136F1; Methods) were both classified as MED12F with high confidence (probability ≥ 0.99), consistent with *MED12*-mutant fibroids whose mutation was not detected in RNA; because driver-gene elevation does not apply to this call, they were left unassigned. Only one OtherF fibroid received a driver-supported call: HF011F was classified as HMGA2F (likely), with *HMGA2* elevated relative to its matched myometrium (3.9 log₂ CPM) but below the level of the HMGA2F fibroids, and with HMGA2F and HMGA1F probabilities that were nearly equal (0.50 and 0.51). One HMGA1F call (MP288F) was supported by the model alone and was left unassigned. Nine OtherF fibroids were classified as MyoF and expressed the myometrial (blue-module) program at the level of myometrium (median eigengene 0.055, vs 0.050 in MyoF and −0.031 in the other OtherF fibroids; Figure 4D); their common fibroid score was lower than that of the other OtherF fibroids (median −0.73 vs 1.05; P = 6 × 10⁻⁷) and of the subtyped fibroids (1.50) but not significantly different from MyoF (−1.22; P = 0.08), suggesting low fibroid content rather than an additional subtype. The remaining 20 OtherF fibroids had no confident call, one of them with elevated driver-gene expression alone. Refitting the one-vs-rest models with each patient left out in turn changed none of the 33 calls or evidence tiers (largest probability change < 0.01; Supplemental Table 11).

**Figure 4.**
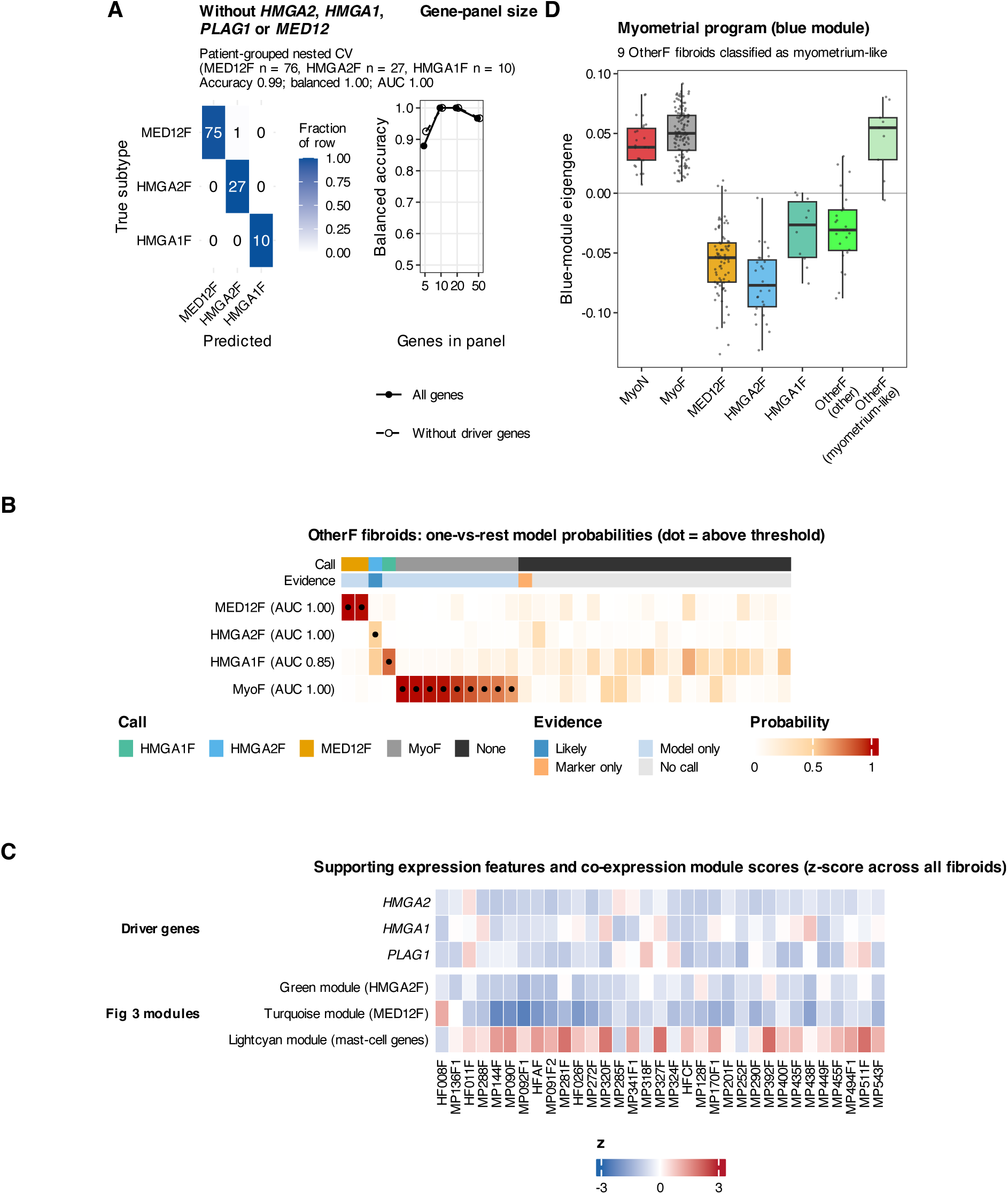
Subtype signatures classify fibroids without genotype information. (A) Left, confusion matrix of a three-class elastic-net classifier (MED12F, HMGA2F and HMGA1F) in patient-grouped nested cross-validation (MED12F n = 76, HMGA2F n = 27, HMGA1F n = 10), with *HMGA2*, *HMGA1*, *PLAG1* and *MED12* excluded from the features; numbers are fibroids and shading is the fraction of each true class. Right, balanced accuracy of panels of the top 5–50 genes, with all genes (solid line) or without the driver genes (dashed line). (B) One-vs-rest elastic-net probabilities for MED12F, HMGA2F, HMGA1F and MyoF in the 33 OtherF fibroids (cross-validated AUC in parentheses); dots mark probabilities above each model’s threshold (≥ 90% precision in cross-validation and probability ≥ 0.5). Bars show the model call and evidence tier. Strong, an HMGA2F or HMGA1F call with probability at least as high as 90% of true members and all non-members in cross-validation, elevation of the driver gene (*HMGA2* for HMGA2F, *HMGA1* for HMGA1F; above the 95th percentile of MED12F and MyoF samples) and agreement with the three-class classifier; Likely, an HMGA2F or HMGA1F call with driver-gene elevation but not the other criteria; Model only, a call without driver-gene elevation, including all MED12F and MyoF calls, for which driver-gene elevation does not apply; Marker only, driver-gene elevation without a model call; No call, neither. Only Strong and Likely calls were accepted as subtype assignments; model-only calls are predictions. (C) Supporting expression features and co-expression module scores for the calls in B, in the same column order: driver-gene expression and the Figure 3 module eigengenes (green, HMGA2F program; turquoise, MED12F program; lightcyan, mast-cell genes), z-scored across all fibroids and capped at ±3. These features come from the same expression profiles as the calls, and driver-gene expression contributes to the evidence tiers. (D) Blue-module (myometrial program) eigengene by group, with OtherF fibroids divided into those classified as MyoF (myometrium-like, n = 9) and the rest (n = 24). Boxes show the median and interquartile range, whiskers extend to 1.5 times the interquartile range, and points are individual samples.

### The subtype programs replicate in independent cohorts

To test whether these programs generalize, we scored nine public datasets (GEO; four RNA-seq studies and five microarray studies; 139 fibroids and 143 myometria; Supplemental Table 8) with signatures derived from our cohort, from which *HMGA2*, *HMGA1*, *PLAG1* and *MED12* were excluded (Methods). The common fibroid program separated fibroids from myometrium in all nine datasets (AUC 0.93–1.00; Figure 5A; Supplemental Figure 4A). Among fibroids, higher MED12F-program scores were associated with lower mast-cell scores in seven of nine datasets (Spearman ρ −0.30 to −0.81; P < 0.05 in five; Figure 5B; Supplemental Figure 4B), consistent with the MED12F-specific loss of the mast-cell module (Figure 3D). *MED12* genotypes supported this link. In GSE204969, the only dataset that reports *MED12* status for each fibroid, all six *MED12*-mutant fibroids had negative mast-cell scores (−1.58 to −0.29), and three of the four wild-type fibroids scored higher than any mutant fibroid (−0.25 to 0.42). In GSE128229, in which all fibroids were reported to be *MED12*-mutant, 14 of 15 fibroids had negative scores. Because microarray *HMGA2* signal could not be placed on the same scale as our RNA-seq data, and three of the five microarray datasets showed almost no *HMGA2* signal range (no fibroid more than 1 log₂ unit above the myometrial median; Supplemental Table 8), *HMGA2*-high fibroids were identified only in the RNA-seq datasets, as those with *HMGA2* expression at or above the lowest level in our HMGA2F fibroids (≥ 5 log₂ CPM). These 5 of 61 fibroids scored higher than other fibroids on the driver-free HMGA2F program (median 1.66 vs 0.14, P = 0.0015) and retained mast-cell expression (0.08 vs −0.77, P = 0.015; Figure 5C; Supplemental Figure 4C), and in the largest RNA-seq dataset (GSE192352, 30 patients with paired fibroid and myometrium) the MED12F and HMGA2F programs were inversely correlated across fibroids (ρ = −0.40, P = 0.029).

**Figure 5.**
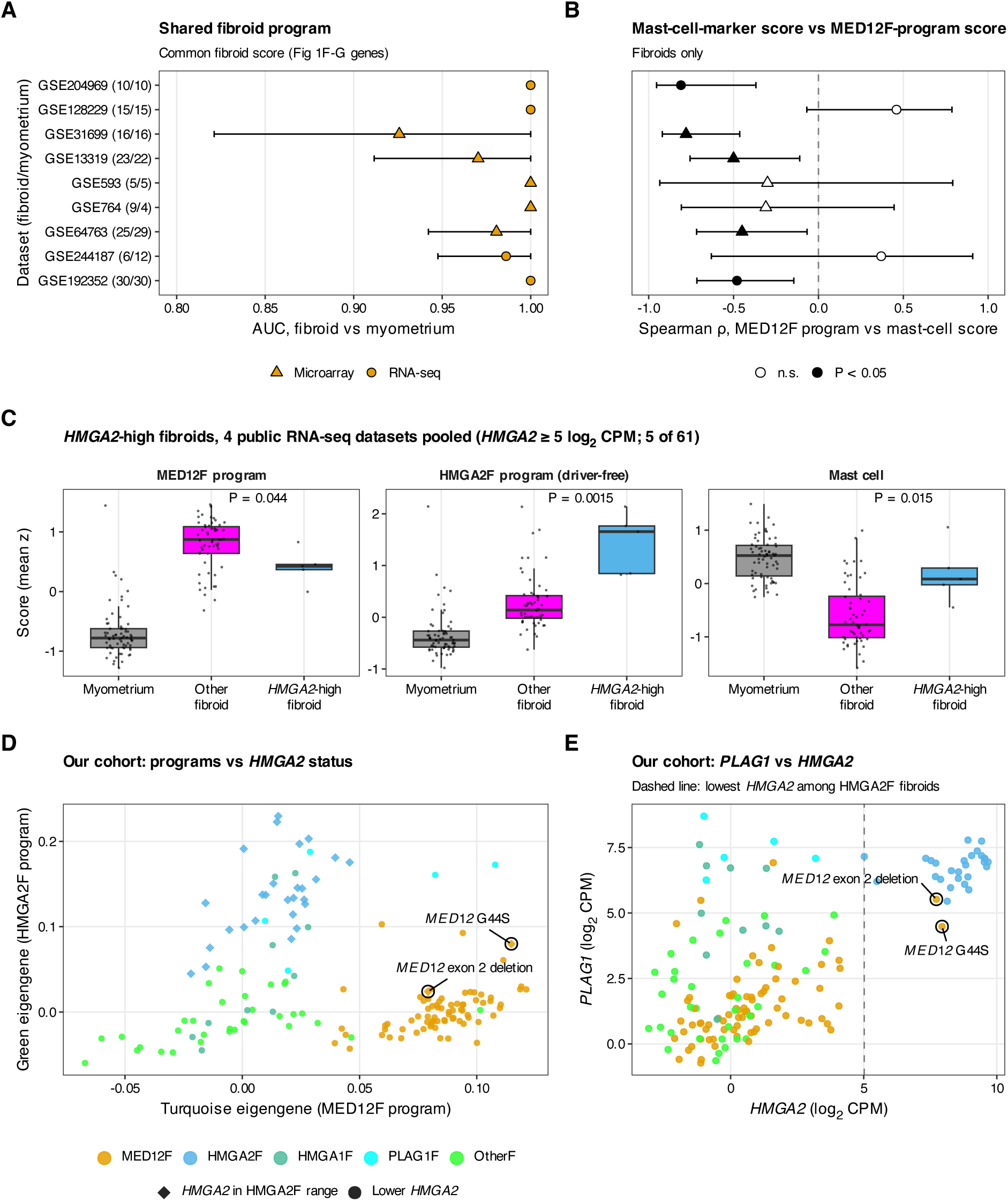
Cross-cohort assessment of the subtype signatures and retained MED12F profiles in *HMGA2*-high, *MED12*-mutant fibroids. (A) Area under the ROC curve (AUC) with DeLong 95% confidence intervals for separating fibroids from myometrium by the common fibroid score (common upregulated minus common downregulated genes; Figure 1F–G) in nine public GEO datasets; numbers in parentheses are fibroids/myometria. Circles, RNA-seq datasets; triangles, microarray datasets. (B) Spearman correlation between the MED12F-program score and the mast-cell score among fibroids in each dataset, with Fisher-z 95% confidence intervals. Datasets and symbol shapes as in A; filled symbols, P < 0.05. (C) MED12F-program, driver-free HMGA2F-program and mast-cell scores in myometrium, *HMGA2*-high fibroids (*HMGA2* ≥ 5 log₂ CPM, the lowest value among HMGA2F fibroids in our cohort) and other fibroids, pooled from the four public RNA-seq datasets (5 of 61 fibroids were *HMGA2*-high; this group is defined by expression, and its genotype is unknown). P values are two-sided Wilcoxon rank-sum tests, *HMGA2*-high vs other fibroids. (D) Turquoise-module (MED12F program) versus green-module (HMGA2F program) eigengenes for all fibroids in our cohort, colored by subtype. Diamonds mark fibroids with *HMGA2* expression within the HMGA2F range; circled are two MED12F fibroids with sequence-confirmed *MED12* exon 2 mutations (G44S and a hotspot deletion) and HMGA2F-level *HMGA2* expression. (E) *PLAG1* versus *HMGA2* expression (log₂ CPM) for all fibroids in our cohort, colored as in D; the dashed line marks the lowest *HMGA2* value among HMGA2F fibroids. In A–C, signature scores are the mean within-dataset z-score of the signature genes measured on each platform (50 hub genes of the turquoise and green modules; all lightcyan-module mast-cell genes); *HMGA2*, *HMGA1*, *PLAG1* and *MED12* are excluded from all signatures. Boxes show the median and interquartile range, whiskers extend to 1.5 times the interquartile range, and points are individual samples.

To determine which cells express these programs, we reanalyzed single-cell RNA-seq of five *MED12*-mutant fibroids and five myometria (GSE162122; 35,256 cells after quality control) (34). Among 11 cell types, the common and MED12F programs were both highest in smooth muscle cells, and in fibroids the MED12F program was next highest in fibroblasts and pericytes (Supplemental Figure 5A–C). In samples with at least 10 smooth muscle cells (four fibroids and three myometria), the common score was higher in every fibroid than in every myometrium, and the MED12F program was higher in all fibroids than in two of the three myometria; the exception was a myometrium with only 14 smooth muscle cells (Supplemental Figure 5D). With counts summed across all cells of each sample, the common score and the MED12F program each separated all five fibroids from all five myometria (AUC 1.00, P = 0.008), whereas the HMGA2F program did not (AUC 0.80, P = 0.15; Supplemental Figure 5E). Dissociation recovered few smooth muscle cells (1–4% of cells in six of the ten samples) and few mast cells (31 cells with a mast-cell expression profile, far more than expected from ambient RNA), so this dataset was used to locate the programs rather than to compare cell-type proportions.

### HMGA2 activation on a MED12-mutant background does not recreate the HMGA2F program

In our cohort, *HMGA2* expression and the MED12F program were not strictly exclusive. Two MED12F fibroids with sequence-confirmed *MED12* exon 2 mutations (c.130G>A, p.G44S, and a 27-bp in-frame deletion, c.117_143del, p.N40_Q48del) expressed *HMGA2* within the HMGA2F range (7.6–8.0 log₂ CPM; HMGA2F 5.0–9.7; myometrium ≤ 0.1; Supplemental Table 9), and nine further MED12F fibroids had intermediate *HMGA2* expression (3.2–4.3 log₂ CPM). Both *HMGA2*-high MED12F fibroids remained within the MED12F cluster, with turquoise-module expression above that of every HMGA2F fibroid (96th and 28th percentiles among MED12F fibroids) and mast-cell depletion (lightcyan module, 4th and 1st percentiles), and showed a partial (G44S; 97th percentile of MED12F) or smaller (deletion; 88th percentile) increase in the green module (Figure 5D; Supplemental Table 11). Both also had elevated *PLAG1* expression (Figure 5E), indicating that *HMGA2* activation extended to *PLAG1* without establishing the HMGA2F program. One fibroid from a public cohort described as entirely *MED12* G44-mutant (GSE128229) also expressed *HMGA2* in this range (5.7 log₂ CPM).

## Discussion

In this study, we set out to define the transcriptional programs of the three major fibroid subtypes, to separate changes shared by all fibroids from those restricted to each driver, and to test whether these programs could assign fibroids to a subtype without genotype information. To do so, we compared RNA-seq profiles of MED12F, HMGA2F and HMGA1F fibroids from a large hysterectomy cohort with myometrium from women without fibroids, and combined differential expression with pathway enrichment, co-expression network analysis and machine-learning classification. We tested the robustness of these results to patient structure, demographic covariates, tissue composition and individual patients, and evaluated the resulting signatures in nine independent public datasets. All three subtypes shared a common program that included proliferation and extracellular-matrix genes, while coordinated subtype-associated programs were identified for MED12F and HMGA2F. These subtype programs classified fibroids even when the driver genes were removed from the classifier, and selected signature associations were observed in independent cohorts.

A question raised by these findings is whether a fibroid’s transcriptional profile reflects its founding driver or simply the driver genes it expresses. The two *HMGA2*-high, *MED12*-mutant fibroids favor the founding driver (Figure 5D–E). Their module profiles argue against admixture with an HMGA2F clone: an HMGA2F fraction large enough to explain their *HMGA2* levels (about half the sample) would have reduced the MED12F program and restored mast-cell expression, and neither occurred. Their elevated *PLAG1* is expected, because *PLAG1* is a known downstream target of *HMGA2* in fibroids: it is elevated in *HMGA2*-overexpressing fibroids, and *HMGA2* overexpression induces *PLAG1* and *IGF2BP2* (33, 35). This relationship is consistent with *HMGA2* and *PLAG1* belonging to the same co-expression module, with the HMGA2F program in the five PLAG1F fibroids (Supplemental Figure 3C) and with the increase of *PLAG1*, *GPR22* and *GRPR* in HMGA1F as well as HMGA2F fibroids, which suggests that *HMGA1* can also induce *PLAG1*. *HMGA2* activation can therefore occur on a *MED12*-mutant background without recreating the HMGA2F transcriptional state. *MED12* mutations and *HMGA2* overexpression are usually described as mutually exclusive (20, 21), but their co-occurrence has been reported (36, 37), and in our earlier study a few *MED12*-mutant fibroids also had high *HMGA2* expression (33). Whether *HMGA2* in these fibroids results from rearrangement or another mechanism remains to be determined. Consistent with a dominant role for the founding driver, classification of fibroids without genotype was unaffected by removing *HMGA2*, *HMGA1*, *PLAG1* and *MED12* from the features (Figure 4A), and the MED12F-associated loss of mast-cell transcripts and the HMGA2F program were also observed in independent cohorts (Figure 5A–C). Introducing a *MED12* G44 mutation into myometrial smooth muscle cells is also sufficient to produce a fibroid-like transcriptional program (38).

*WIF1*, a secreted Wnt antagonist about 0.8 Mb upstream of *HMGA2*, is among the *HMGA2*-subtype markers of Mehine et al. (20), raising the possibility that 12q14–15 rearrangements activate it together with *HMGA2* in cis. Our data argue against simple co-activation. *WIF1* was increased in HMGA2F fibroids (log₂ fold change 3.8 versus MyoN; Supplemental Table 2), but within HMGA2F fibroids it was not correlated with *HMGA2* (Spearman ρ = −0.03). *WIF1* was similarly increased in MED12F fibroids (log₂ fold change 3.0), in which *HMGA2* was mostly low and again uncorrelated with *WIF1* (ρ = 0.10), and in HMGA1F fibroids (log₂ fold change 4.3), in which *HMGA2* was not elevated to HMGA2F levels. In the co-expression network, *WIF1* belonged to the MED12F (turquoise) module and correlated with the green module eigengene (kME 0.61). *WIF1* therefore appears to be part of a Wnt-related program shared by the fibroid subtypes rather than a passenger of *HMGA2* rearrangement. Wnt/β-catenin signaling is central to the uterine mesenchyme: in mouse models, deleting β-catenin from Müllerian duct mesenchyme disrupts myometrial differentiation (39), and expressing a constitutively active β-catenin in uterine stroma and smooth muscle produces mesenchymal tumors and fibrosis (40). In human fibroid cells, *MED12* is required for Wnt/β-catenin signaling (41). In a study combining expression and mass spectrometry analyses, β-catenin was increased in fibroids relative to myometrium regardless of *MED12* mutation status, *WIF1* was the most strongly upregulated Wnt inhibitor, and a stiff extracellular matrix increased β-catenin in fibroid cells (42), consistent with our finding that *WIF1* is increased in several subtypes. Increased *WIF1* in MED12F, HMGA2F and HMGA1F fibroids may therefore reflect feedback restraint of Wnt signaling. Because our curated Wnt/β-catenin gene set was not enriched in any subtype (Figure 2C), any such activation is likely modest or limited to some cells; measuring β-catenin activity and *WIF1* protein in each subtype could test this.

Among the subtype-restricted changes, the loss of *CTSG* in MED12F fibroids reflects the tumor microenvironment rather than tumor-cell expression. *CTSG* belonged to a co-expression module made up of mast-cell genes (*TPSAB1*, *TPSB2*, *CPA3*, *KIT*, *MS4A2* and *HDC*; Figure 3D), correlated with a mast-cell marker score within every tissue group (pooled within-group ρ = 0.47; ρ = 0.49 in MED12F and 0.91 in HMGA2F) and only weakly with a neutrophil score (ρ = 0.18), and the mast-cell score was lowest in MED12F fibroids (median z −1.27, vs 0.62 in MyoF, 0.10 in HMGA2F and −0.05 in HMGA1F), whereas neutrophil scores differed little between groups. Mast-cell marker scores were inversely associated with the MED12F program in five of nine public datasets (Figure 5B; Supplemental Figure 4B), consistent with lower mast-cell content in MED12F fibroids. Histological studies of mast cells in fibroids disagree: two found more mast cells in fibroids than in adjacent myometrium (43, 44), whereas a third found about one-third as many (45). Our transcript-based mast-cell scores were lower in all three subtypes than in MyoF and lowest in MED12F fibroids. Differences in subtype composition between cohorts, and in how mast cells were measured (counts in selected microscopic fields versus transcript abundance across the whole sample), may contribute to these discrepancies. Measurement matters for single-cell approaches as well: although mast cells are a resident leukocyte population of the myometrium and are present in fibroids (46–48), single-cell RNA-seq of *MED12*-mutant fibroids and myometrium reported no mast cells (34). In our reanalysis of those data, only 31 of 35,256 cells had a mast-cell expression profile, fewer in fibroids than in myometrium (0.47 vs 2.0 per 1,000 cells; Supplemental Figure 5), consistent with the loss of most mast cells during tissue dissociation; bulk transcript abundance is not subject to this loss. Whether mast cells are excluded from or lost within MED12F fibroids, and whether this affects fibroid growth or symptoms, remains to be tested, for example by tryptase immunohistochemistry.

Of the four downregulated common genes in Figure 2A, *ADH1B* and *PON3* correlated strongly across all samples (ρ = 0.78), but this reflected their shared loss in fibroids: both belonged to the myometrial (blue) co-expression module, and within tissue groups they were only weakly correlated (pooled within-group ρ = 0.25). Their coordinated reduction therefore marks loss of a myometrial program common to all subtypes rather than a shared pathway.

Several of the shared and subtype-restricted changes agree with earlier reports. *TDO2*, the rate-limiting enzyme of the kynurenine pathway, has been described as a *MED12*-mutation-specific gene that promotes fibroid growth through the aryl hydrocarbon receptor (49, 50). In our cohort, *TDO2* was a common gene: it increased most in MED12F fibroids (log₂ fold change 6.6 versus MyoN) but also in HMGA2F and HMGA1F fibroids (3.9 and 4.3), supporting investigation of this pathway in fibroids beyond the *MED12*-mutant subtype. Our results also replicate those of our previous study (33) in a larger cohort: HMGA1F fibroids were the closest to myometrium (Figure 1B), *HOXA13* was increased in MED12F and HMGA2F fibroids (log₂ fold change 2.4 and 2.8) but not in HMGA1F fibroids, and *KRT19* was reduced in MED12F and HMGA2F fibroids (−3.0 and −6.4) but not in HMGA1F fibroids.

In contrast to the large differences between fibroids and myometrium, myometrium from women with fibroids differed little from myometrium from women without fibroids (45 DEGs, with small fold changes). Our earlier studies reported differences between these tissues (32), including higher *TGFB3* and *CCND1* in MyoF (28), but neither gene differed between MyoF and MyoN here (log₂ fold change 0.00 and 0.24). This difference may reflect adjustment for sequencing batch and the exclusion of samples with endometrial contamination, 30 of 33 of which were MyoF or MyoN samples (Supplemental Figure 1A). Small field effects in fibroid-associated myometrium therefore cannot be excluded, but they are minor compared with the differences between fibroids and myometrium.

Whether *HMGA1*-overexpressing fibroids form a distinct subtype has been debated, in part because they are uncommon and *HMGA1* is also expressed in myometrium. Several features of our data support treating them as a separate subtype. HMGA1F fibroids expressed the common fibroid program, with about half of their DEGs shared with both other subtypes, so they are fibroids by the same transcriptional criteria as MED12F and HMGA2F. They were also distinguishable from both other subtypes. In direct comparisons, 365 protein-coding genes differed in HMGA1F from both MED12F and HMGA2F (Supplemental Table 11), and all ten HMGA1F fibroids were classified correctly by the three-class classifier, including when the driver genes were excluded. Their pathway profile differed from that of each of the other subtypes: unlike MED12F and HMGA2F, they did not show depletion of immune and inflammatory gene sets, and their mast-cell scores were near those of HMGA2F rather than MED12F fibroids. At the same time, HMGA1F fibroids shared 120 DEGs with HMGA2F alone, including *PLAG1*, *GPR22* and *GRPR*, consistent with a *PLAG1*-linked program common to the two HMGA-driven subtypes (20). HMGA1F fibroids may therefore be best viewed as a distinct subtype related to HMGA2F, rather than as a variant of it or of MED12F, with the caveats noted below.

### Limitations

The HMGA1F group was small (n = 10), so HMGA1F-specific results have less power and should be confirmed in larger cohorts; concordance between the paired and unpaired models was lower for HMGA1F than for the other subtypes, and its one-vs-rest model was the weakest (cross-validated AUC 0.85). Subtypes other than MED12F were assigned from RNA-seq by a fold-change rule with an expression floor (Methods); *HMGA1* is expressed in myometrium, so HMGA1F assignment is the least certain, and DNA-level confirmation of *HMGA1*, *HMGA2* and *PLAG1* rearrangements was not available. Eight fibroids with NRF2 activation, most with RNA-level evidence of *FH* inactivation, were excluded by a rule defined after these fibroids were noticed; including them changed the HMGA1F results but not those of the other subtypes. Their *FH* status was inferred from RNA-seq and awaits confirmation by immunohistochemistry and DNA sequencing. Because seven of these fibroids had originally been classified as HMGA1F, subtype assignment by *HMGA1* expression alone may include FH-deficient fibroids or fibroids of the recently described NRF2-activated subtype, which lack *MED12*, *HMGA2* and FH alterations and, like FH-deficient fibroids, express high levels of *AKR1B10* (51). The public datasets used for validation mostly lacked subtype genotypes, and microarrays did not reliably measure *HMGA2* expression, so subtype-level replication rests on *HMGA2* expression in four RNA-seq datasets and on one genotyped cohort. Classification of OtherF fibroids was based on expression and requires genetic confirmation; OtherF fibroids classified as MyoF more likely reflect low fibroid content than an additional subtype; OtherF fibroids without a confident call may belong to rarer subtypes that were not represented in our training data, such as fibroids with SRCAP-complex alterations and H2A.Z deficiency (52), NRF2-activated fibroids (51) or FH-deficient fibroids (20).

In summary, the analyzed fibroids driven by *MED12* mutation, *HMGA2*– or *HMGA1*-over-expression shared a common transcriptional program, while the subtype programs were associated with driver-defined groups and the two *HMGA2*-high, *MED12*-mutant fibroids retained the MED12F program. MED12F fibroids are marked by a program enriched for synaptic-signaling genes and by depletion of mast cells, and HMGA2F fibroids by an *HMGA2*–*PLAG1* co-expression program. These programs provide a candidate approach to expression-based subtype assignment, including exploratory assignment of fibroids without an identified driver. The shared program points to targets that may apply to all fibroids, whereas the subtype-restricted programs, including differences in the tumor microenvironment, suggest that treatment and prevention strategies may need to be tailored to fibroid subtype.

## Methods

### Sex as a biological variable

Only female patients were studied because uterine fibroids arise in the uterus.

### Samples and preprocessing

#### Samples

Myometrial samples from non-fibroid patients (MyoN), and samples from fibroids and matched myometria (MyoF) were obtained following total hysterectomy from women aged 28–59 years at surgery, of self-identified race and ethnicity; one patient (aged 59) was postmenopausal. No fibroids were detected by ultrasound prior to surgery in the non-fibroid patients. Fibroids were classified by driver status as *MED12*-mutant (MED12F), *HMGA2*-overexpressing (HMGA2F), *HMGA1*-overexpressing (HMGA1F), *PLAG1*-overexpressing (PLAG1F), or without an identified driver (OtherF). *MED12* mutations were identified from RNA-seq data and/or by PCR amplification of *MED12* exons 1 and 2 from genomic DNA followed by Sanger sequencing. For this study, *MED12* exon 2 (c.100–c.204) and 25 bp of each flanking intron were genotyped in every MED12F fibroid from the RNA-seq alignments (mapping quality ≥ 10 and base quality ≥ 13; at least 5 supporting reads, depth ≥ 10 and variant allele fraction ≥ 0.10; wild-type sequence from 12 MyoF samples, none of which had a variant call). For one fibroid without an alignment file and for fibroids without a call in the alignments, the sequencing reads containing exon 2 or its splice junctions were extracted and aligned to the spliced exon 1–3 sequence. A variant was detected in all 76 MED12F fibroids in the final dataset: G44 substitutions in 48, L36R or Q43P in 5, in-frame deletions or insertions, a frameshift or aberrant exon 2 splicing in 15, and c.100-8T>A, its 6-nt intronic insertion at the exon 2 acceptor, or deletions spanning the intron 1/exon 2 boundary in 8 (Supplemental Table 9). Fibroids without a *MED12* mutation were assigned from RNA-seq with a single written rule, computed in the analysis code after contamination filtering (Supplemental Table 10). For each fibroid, log₂ counts per million (TMM-normalized, prior count 2) of *HMGA2*, *HMGA1* and *PLAG1* were compared with the patient’s own MyoF (or, for the 23 fibroids whose patient had no MyoF in the final dataset, with the median of all MyoF). A driver gene was considered activated when it was at least 5-fold (*HMGA2*), 2-fold (*HMGA1*) or 5-fold (*PLAG1*) above that reference and also reached the level of clearly activated fibroids (at least 4.5, 4.6 and 5.5 log₂ CPM, respectively; each floor lies in a gap between activated and non-activated fibroids). Calls were made in the order MED12F, HMGA2F, HMGA1F, PLAG1F. Because *HMGA2* and *HMGA1* both induce *PLAG1*, *PLAG1* activation was counted only in fibroids without *HMGA2* or *HMGA1* activation, so that PLAG1F denotes *PLAG1* activation independent of the HMGA genes. Fibroids with no activated driver gene, or with both *HMGA2* and *HMGA1* activated, were classified as OtherF. Compared with the earlier, partly judgment-based labels, this rule moved three fibroids from OtherF to HMGA2F, five from OtherF to HMGA1F and two from HMGA1F to OtherF. Two fibroids originally classified as MED12F, in which no *MED12* exon 2 variant was detected in RNA (below) and no genomic sequencing result was available, were also assigned by the rule; neither had an activated driver gene, so both were classified as OtherF. Comparator tissues were MyoF and MyoN. Five samples flagged during curation were excluded from the analysis: two MyoF samples likely mislabeled as cervix, and three MyoN samples whose pathology reports indicated a fibroid or other atypical findings. Eight fibroids with NRF2 pathway activation, a feature of fumarate hydratase (FH)-deficient fibroids, were also excluded (seven HMGA1F and one OtherF; see NRF2 activation and FH status). The final dataset comprised 299 samples from 179 patients: 26 MyoN, 122 MyoF, 76 MED12F, 27 HMGA2F, 10 HMGA1F, 5 PLAG1F and 33 OtherF (Supplemental Table 1). Sequencing was performed in two platform batches (NextSeq 500 and NovaSeq 6000), which were included as a covariate in all models.

#### Endometrial contamination

Because myometrial samples obtained at hysterectomy may include adjacent endometrium, each sample was scored for endometrial epithelial content as the mean z-score of log₂ counts per million for *EPCAM*, *CDH1*, *PAX8*, *CLDN3*, *CLDN4* and *SCGB2A1* (Supplemental Figure 1A). Samples scoring more than three median absolute deviations above the myometrial median were flagged. Flagged MyoN (n = 6), MyoF (n = 24) and OtherF (n = 3) samples were excluded before all downstream analyses. Two MED12F fibroids with low-level signal just above the threshold were retained, as their ten nearest neighbors in principal component space were all MED12F fibroids.

#### NRF2 activation and FH status

Because NRF2 pathway activation characterizes FH-deficient fibroids and a recently described NRF2-activated fibroid subtype (51), each fibroid was scored as the mean log₂ difference from the myometrial (MyoN + MyoF) median of eight NRF2 target genes (*AKR1B10*, *NQO1*, *ABCC3*, *TXNRD1*, *GCLM*, *SRXN1*, *AKR1C1* and *SLC7A11*) in batch-corrected VST data. Fibroids with *AKR1B10* at least 4-fold above the myometrial median and an NRF2 score above that of every myometrial sample were classified as NRF2-activated. Eight fibroids met these criteria (seven originally classified as HMGA1F and one as OtherF) and were excluded from all analyses before subtype assignment. This rule was defined after these fibroids were noticed as outliers; results with them included are reported in Supplemental Table 11. *FH* was examined in the RNA-seq alignments (Rsamtools, GenomicAlignments) for exon coverage relative to MyoN, for single-nucleotide variants and small indels in *FH* exons (minimum depth 10, at least four supporting reads, variant allele fraction ≥ 0.15; classified as somatic when absent from the patient’s matched MyoF) and for allelic imbalance at SNPs heterozygous in the matched MyoF. *FH* variants or reduced *FH* expression were found in six of the eight fibroids; these fibroids will be described separately. After exclusion, no remaining fibroid met the NRF2 criteria; one MED12F fibroid had low *FH* expression (2.5-fold below the myometrial median) without NRF2 activation and was retained. *ABCC3* and *NQO1* were above the myometrial median in seven and five of the ten HMGA1F fibroids, respectively, with no fibroid meeting the NRF2 criteria.

#### RNA sequencing and quantification

Libraries were prepared from total RNA with ribosomal RNA depletion, using New England Biolabs or KAPA library preparation kits, and sequenced as paired-end reads on Illumina NextSeq 500 and NovaSeq 6000 instruments to a target depth of 50 million reads per sample. Read lengths, determined from the sequence files, were 2 × 75 bp (30 samples), 2 × 100 bp (252 samples) or 2 × 150 bp (17 samples). Both library kits were used across the study, and kit differences may contribute to the sequencing batch effect (below). Reads were adapter– and quality-trimmed, without cropping to a common length, with TrimGalore v0.6.5, aligned to the human reference genome, GRCh38, with STAR version 2.6.1c, and summarized to gene-level counts with STAR’s quantMode GeneCounts option.

#### Gene annotation and filtering

Ensembl gene IDs (version suffixes removed) were annotated with gene symbol, Entrez ID, gene name and biotype using org.Hs.eg.db. Genes were retained if they had at least 15 counts in at least as many samples as the smallest tissue group (5 samples), leaving 27,148 genes.

### Exploratory analysis and batch assessment

Counts were transformed with DESeq2’s variance-stabilizing transformation (VST; blind = FALSE, design ∼ batch + tissue type). The 10,000 most variable genes were selected with scran (modelGeneVar, getTopHVGs). Principal component analysis (PCA) used the first 20 components (exact singular value decomposition), and UMAP embeddings were computed from those components with scater. Robustness of the UMAP structure was assessed over 36 settings (15, 30 or 50 neighbors; minimum distance 0.01 or 0.3; 10, 20 or 30 principal components; with and without batch correction) as the fraction of each sample’s 10 nearest neighbors in its own group, and by silhouette width.

For display and co-expression analysis, the platform batch effect was removed from VST values with limma::removeBatchEffect, protecting tissue type in the design matrix. Batch-corrected values were used for PCA/UMAP displays, heatmaps and co-expression analysis, but never for differential expression or classification. The variance in each principal component explained by each metadata variable was estimated with scater::getExplanatoryPCs, before and after correction. Sequencing batch explained 19% and 50% of the variance in principal components 1 and 2 before correction and 2% and 2% after (R² from linear regression of each component on batch; Supplemental Figure 1B).

### Differential expression

Differential expression was tested with DESeq2 as the primary model. Because subtype comparisons were made against myometrium from independent donors, within-patient correlation was assessed in sensitivity analyses using a linear mixed model with patient as a random effect (dream) and a paired model of fibroids versus matched myometrium (see Patient-aware models).

#### DESeq2 model

Differential expression was tested with DESeq2 using the design ∼ batch + tissue type, with MyoN as the reference level. Wald tests were applied to each contrast and P values were adjusted with the Benjamini–Hochberg method (independent filtering at alpha = 0.05). Log2 fold changes were shrunk with the adaptive shrinkage estimator ashr. Contrasts were MED12F, HMGA2F, HMGA1F and MyoF, each versus MyoN. Because MyoF versus MyoN yielded few DEGs at the standard thresholds, this contrast was also examined at FDR < 0.05 without a fold-change threshold, with dream, and with age and race as covariates (Supplemental Table 11).

#### Combined fibroid contrasts

To compare major fibroid subtypes as a group with each myometrium type, a no-intercept model (∼ 0 + tissue type + batch) was fit. Combined-fibroid contrasts averaged the MED12F, HMGA2F and HMGA1F coefficients with equal weights (1/3 each) and compared that average with MyoF or MyoN. As sensitivity analyses, the subtype coefficients were instead weighted by sample size, and all three subtypes were pooled into a single fibroid group (∼ batch + pooled group).

#### Direct subtype comparisons

Subtypes were compared with each other directly (MED12F vs HMGA2F, MED12F vs HMGA1F, HMGA2F vs HMGA1F), and each subtype was compared with MyoF. Because both subtypes share the same reference, each direct contrast tests whether a gene’s change relative to myometrium differs between the two subtypes.

#### Subtype-specific genes

A gene was defined as specific to a subtype if it was significant (FDR < 0.05) in the same direction against MyoN and against each of the other two subtypes. This was evaluated without a fold-change threshold and with |log₂ fold change| > 1 in every test.

### Patient-aware models

#### Paired fixed-effect model

To exploit patient-matched myometrium, a paired DESeq2 model (∼ patient + tissue type) was fit to MyoF, MED12F, HMGA2F and HMGA1F samples from patients contributing at least two such samples (180 samples from 85 patients: 83 MyoF, 68 MED12F, 21 HMGA2F and 8 HMGA1F), with MyoF as the reference. Batch was added only when it varied within patients and the design remained full rank. For comparison, an unpaired model (∼ batch + tissue type) was fit to the same samples. The two models were compared by DEG counts, Spearman correlation of log₂ fold changes, Jaccard overlap of significant genes, and retention of the 100 most significant unpaired DEGs.

#### Linear mixed model (dream)

To model within-patient correlation across all samples, including single-sample MyoN donors, counts were analyzed with the variancePartition dream framework. Counts were TMM-normalized (edgeR), converted to log-CPM with precision weights (voomWithDreamWeights), and fit with ∼ 0 + tissue type + batch + (1 | patient). Contrasts were built with makeContrastsDream; degrees of freedom used the Satterthwaite approximation, followed by empirical Bayes moderation. Contrasts covered each subtype and MyoF versus MyoN, each subtype versus MyoF, and the three subtype-versus-subtype comparisons. The same model without the random effect was fit to isolate the contribution of patient modeling, and dream results were compared with the DESeq2 results as above.

### Sensitivity analyses

#### Demographic covariates

To assess confounding, the primary DESeq2 model was refit with age, self-reported race, or both as additional covariates. Age was standardized (mean-centered and scaled to unit variance). Race categories with fewer than three samples were combined into “Other”. All models, including the unadjusted reference, were fit on the 292 samples with complete covariate data. For each subtype-versus-MyoN contrast, adjusted and unadjusted results were compared by Spearman correlation of shrunken log₂ fold changes, Jaccard index of significant genes (FDR < 0.05), and the proportion of the 100 most significant unadjusted DEGs that remained significant in the same direction. Age was compared between MyoN donors and women with fibroids with the Wilcoxon rank-sum test, counting each patient once, and across tissue groups with the Kruskal–Wallis test, counting each patient once per group.

#### Tissue composition

To test whether differences in vascular content contributed to the differential expression results, each sample was scored for endothelial content as the mean z-score of log₂ counts per million for *PECAM1*, *CDH5*, *VWF*, *CLDN5*, *EMCN*, *ESAM*, *TIE1* and *KDR*. Endothelial scores of each fibroid group were compared with those of myometrium (MyoN + MyoF) by Wilcoxon rank-sum tests with Benjamini–Hochberg correction, and correlated with the Figure 2A genes and the WGCNA module eigengenes within tissue groups (Spearman correlation after removing group means). The primary DESeq2 model was refit with the standardized endothelial score as an additional covariate and compared with the unadjusted model as described above.

#### Leave-one-patient-out stability

For each patient, all of that patient’s samples were removed and the primary model was refit (179 refits). For the 200 most significant DEGs in each subtype-versus-MyoN contrast, stability was defined as the fraction of refits in which the gene remained significant (FDR < 0.05) with the same direction of change. Patient influence was summarized as the percentage of these key DEGs lost when that patient was removed. Contamination sensitivity. The primary model was refit with the endometrial-contamination cutoff set at 2.5 and 3.5 median absolute deviations, with the two borderline MED12F fibroids also removed, and with no exclusion; DEG sets were compared with the primary results by Jaccard index. The contamination score was tested for association with age, BMI, race, parity, smoking and platform (Spearman correlation or Kruskal–Wallis test). NRF2-activated fibroids. The primary model was refit with the eight NRF2-activated fibroids returned to their original groups. Composition. Marker scores (mean z-score of three to five marker genes) were computed for eight cell types (leukocyte, macrophage, T cell, mast cell, fibroblast, smooth muscle, endothelial and erythrocyte) and regressed out of the module eigengenes and the common score, using all eight cell types, the six cell types that are not part of the fibroid proper (immune, mast, endothelial and erythrocyte), the same without mast cells, or smooth muscle and fibroblast only; subtype separation (AUC) was compared before and after adjustment.

### DEG sets and overlap analysis

For overlap analyses and gene lists, DEGs were defined as genes with FDR < 0.05, |shrunken log₂ fold change| > 1, and average log₂ counts per million > 1 across all samples (edgeR::aveLogCPM). Upregulated and downregulated genes were analyzed separately. Analyses were repeated with all genes and with protein-coding genes only (biotype from org.Hs.eg.db).

Overlaps between contrasts were displayed as Venn diagrams (ggVennDiagram), area-proportional Euler diagrams (eulerr) and UpSet plots (ComplexHeatmap), all built from the same gene lists. Two sets of contrasts were compared: (i) MyoF vs MyoN and combined fibroids vs MyoF and vs MyoN; (ii) MED12F, HMGA2F and HMGA1F, each vs MyoN. Genes shared by all three subtypes were termed common. Genes in one subtype’s list but in neither of the other two were termed unique within the filtered lists; statistical subtype specificity was assessed separately with the direct tests described above.

#### Fold-change concordance

Agreement between subtypes was assessed for the protein-coding DEGs shared by all three subtypes and for all protein-coding DEGs found in at least one subtype, using ashr-shrunken log₂ fold changes versus MyoN. For each pair of subtypes, we calculated the Spearman correlation of fold changes, the percentage of genes changing in the same direction, and the slope of an ordinary least-squares regression of one subtype’s fold changes on the other’s, fitted to the shared genes.

### Functional enrichment, transcription factor activity and co-expression

#### Over-representation analysis

Common and unique DEG lists were tested with clusterProfiler for Gene Ontology Biological Process and Molecular Function terms, KEGG pathways, Reactome pathways (ReactomePA), WikiPathways and MSigDB Hallmark gene sets (via msigdbr), and Disease Ontology terms (DOSE). The background universe was all genes tested in the DESeq2 subtype contrasts. Lists with fewer than five genes were not tested. Terms with Benjamini–Hochberg-adjusted P < 0.05 were reported. For Supplemental Figure 3A, GO Biological Process enrichment of the eight common and unique gene lists (up– and downregulated separately) was compared with compareCluster, redundant terms were removed with simplify (semantic-similarity cutoff 0.7), and the three most significant terms per list are shown.

#### Gene set enrichment analysis

For each subtype versus MyoN, genes were ranked by shrunken log₂ fold change, keeping the strongest entry per symbol. GSEA (clusterProfiler) was run against MSigDB Hallmark sets (minimum size 15) and five curated fibroid-relevant sets: extracellular matrix, TGF-β signaling, Wnt/β-catenin, smooth muscle contraction and hormonal response (3–12 genes each; Supplemental Table 4), together with published subtype marker sets used as positive controls for subtype assignment (upregulated genes from Table 1 of Mehine et al. (20): 18 *MED12*-subtype and 13 *HMGA2*-subtype genes; *HMGA2* itself, which defines the subtype, and *WIF1*, which lies about 0.8 Mb upstream of *HMGA2* and may be co-activated in cis, were excluded a priori). P values were computed without a lower bound (eps = 0) and adjusted with Benjamini–Hochberg. Because several curated sets were small, per-sample set scores were also compared between each subtype and MyoN with Wilcoxon rank-sum tests and with linear mixed models including patient as a random effect (lmerTest; a linear model when no patient contributed more than one sample), with Benjamini–Hochberg correction. For the immune Hallmark sets depleted in MED12F or HMGA2F, leading-edge genes were classified as leukocyte genes (eight pan-leukocyte genes plus genes correlated with *PTPRC* at ρ ≥ 0.6), and set scores were refit with a leukocyte score (mean z-score of the eight pan-leukocyte genes: *PTPRC*, *CD53*, *LAPTM5*, *CORO1A*, *LCP1*, *CD37*, *CD48* and *LCP2*) as a covariate, using all leading-edge genes or only the non-leukocyte genes.

#### Key-gene heatmap and gene-set scores

Genes shown in Figure 2A were drawn from the protein-coding common and unique lists. To avoid genes driven by a few extreme samples, a gene was eligible only if at least 75% of fibroids of each relevant subtype lay beyond the myometrial (MyoN + MyoF) median in the direction of its fold change. Eligible unique genes were ranked by |log₂ fold change| and common genes by their smallest |log₂ fold change| across the three subtypes. Rows show row-scaled batch-corrected VST values; samples and genes were ordered by hierarchical clustering (Euclidean distance, complete linkage) within tissue groups and gene sets, respectively. Figure 2B shows Hallmark sets with GSEA FDR < 0.05 in at least one subtype (up to 25, ranked by maximum |NES|). Per-sample gene-set scores (Figure 2C–D) were the mean z-score of batch-corrected VST values across the set’s genes, with z-scores computed over MyoN, MyoF, MED12F, HMGA2F and HMGA1F samples; significance for these sets was taken from GSEA. Representative genes (Figure 2E) are shown as batch-corrected VST values with DESeq2 FDR versus MyoN.

#### Transcription factor activity

Activities were inferred from VST expression collapsed to gene symbols (most variable Ensembl ID per symbol), using DoRothEA regulons of confidence A–C and VIPER (scaled method, minimum regulon size 4). Activities were compared between each subtype and MyoN with limma (∼ 0 + tissue type + batch), using moderated t-statistics and Benjamini–Hochberg correction. Supplemental Figure 3B shows the 30 TFs with the largest |t| among those with FDR < 0.05 in at least one subtype.

#### Co-expression networks

A signed weighted gene co-expression network (WGCNA) was built from the 5,000 most variable genes in batch-corrected VST data. Genes with non-finite values or zero variance were removed. The soft-thresholding power was evaluated with pickSoftThreshold. No power reached the scale-free fit criterion (R² ≥ 0.85; maximum 0.84 at powers 16 and 20), as is common when samples fall into distinct groups, so the power recommended for signed networks with more than 40 samples, 12, was used (scale-free fit R² = 0.78; mean connectivity 19). Modules were detected with blockwiseModules (signed topological overlap, minimum module size 30, merge cut height 0.25). Module eigengenes were correlated with tissue-type indicators (Pearson correlation, Student’s t-test P values). Modules whose eigengene correlated with at least one of MyoN, MyoF, MED12F, HMGA2F or HMGA1F at |r| ≥ 0.5 are shown in Figure 3; the grey module of unassigned genes was excluded. Each module was annotated with its top GO Biological Process term (over-representation against all network genes, clusterProfiler) and its five hub genes, defined by module membership (kME, the correlation of a gene’s expression with the module eigengene). Because WGCNA names modules by size, the four modules discussed in the text were identified by content and given fixed colors: lightcyan, the module containing most mast-cell marker genes; green, the module containing *HMGA2*; turquoise and blue, the modules most positively correlated with MED12F and MyoF, respectively. Robustness was assessed by rebuilding the network from VST data corrected for platform only (no tissue protection) and matching modules by gene overlap (Jaccard index), by module preservation statistics (modulePreservation, 50 permutations) between platforms and between two random halves of the patients, and by module–group correlations computed within each platform without batch correction.

### Subtype classification

#### Subtype classifier

A multinomial elastic-net classifier (glmnet; alpha = 0.5, grouped penalty) was trained to distinguish MED12F, HMGA2F and HMGA1F. Features were the 5,000 most variable genes in uncorrected VST data; batch-corrected values were excluded because their correction used tissue labels. Classes were weighted inversely to their frequency. Performance was estimated with nested cross-validation: 5 outer folds and 5 inner folds, both grouped by patient so that a patient’s fibroids were never split between training and test sets. Within each outer training fold, the top k genes (k = 5, 10, 20, 50) were selected by summed absolute coefficient and refit with a ridge penalty before predicting the held-out fold. Performance was reported as accuracy, balanced accuracy and multiclass AUC (Hand–Till; pROC). The final panel used the smallest k with balanced accuracy within 0.05 of the best, refit on all samples. To test whether classification depended on the driver genes, nested cross-validation was repeated with *HMGA2*, *HMGA1*, *PLAG1* and *MED12* removed from the features. To classify OtherF fibroids, four binary elastic-net models (MED12F, HMGA2F, HMGA1F and MyoF, each versus all other samples of these groups; alpha = 0.5, classes balanced by weighting) were trained on the same features with patient-grouped nested cross-validation. Each model’s threshold was the lowest probability giving ≥ 90% precision in cross-validation, with a minimum of 0.5. An OtherF fibroid was assigned the subtype with the highest probability above threshold, or MyoF if only the MyoF model was positive. Calls were graded by model confidence (probability at least as high as 90% of true members and every non-member in cross-validation), driver-gene expression (*HMGA2* for HMGA2F and *HMGA1* for HMGA1F above the 95th percentile of MED12F and MyoF samples) and agreement with the three-class classifier. Only calls supported by driver-gene expression were treated as subtype assignments. Classifier robustness was assessed with gene selection and normalization (TMM log₂ CPM, 5,000 most variable genes) repeated inside each training fold, with and without platform centering and the driver genes; with 20 repeated runs using patient-grouped folds stratified by subtype (so that every training set contained HMGA1F fibroids); by training on one platform and testing on the other; and with 100 permutations of subtype labels between patients with the same number of fibroids. The one-vs-rest OtherF calls were also refit with each patient left out in turn.

External validation. Public datasets were identified in GEO and downloaded with GEOquery 2.80.0: RNA-seq, GSE204969 (49), GSE128229 (53), GSE192352 (54) and GSE244187 (55); microarrays, GSE31699 (56) on Illumina HumanHT-12, GSE13319 (57) on Affymetrix U133 Plus 2.0 (human samples only), GSE593 (58) on U133A, GSE764 (59) on Hu6800 and GSE64763 (60) on U133A 2.0. Leiomyosarcomas and cultured or treated cells were excluded, and GSE52618 was not used because its platform measures long noncoding RNAs. RNA-seq counts (NCBI-generated, or author-supplied for GSE244187) were converted to log₂ counts per million with edgeR after removing genes with fewer than one count per million in at least three samples; microarray values were log₂-transformed where needed and collapsed to the probe with the highest mean expression per gene symbol. Technical replicates were averaged (GSE13319 and GSE192352). Signatures were the 50 hub genes (highest module membership) of the turquoise (MED12F), green (HMGA2F) and blue (myometrial) modules, all lightcyan-module (mast-cell) genes and the common upregulated and downregulated protein-coding DEGs, with *HMGA2*, *HMGA1*, *PLAG1* and *MED12* removed from all signatures. Genes were z-scored within each dataset, and each sample’s score was the mean z-score of the signature genes measured (at least six). Fibroid–myometrium separation was summarized by AUC, relationships among scores in fibroids by Spearman correlation, and group differences by two-sided Wilcoxon rank-sum tests. For Figure 5, 95% confidence intervals were computed for AUCs by DeLong’s method (pROC) and for Spearman correlations by Fisher’s z transformation. *HMGA2*-high fibroids were defined in RNA-seq data as *HMGA2* ≥ 5 log₂ CPM, the lowest value among HMGA2F fibroids in our cohort; in our cohort, *HMGA2* expression was compared across subtypes on the same scale, and module eigengenes of *HMGA2*-high MED12F fibroids were compared with the MED12F and HMGA2F distributions.

Single-cell validation. Filtered 10x Genomics count matrices for GSE162122 (34) (12 libraries from five *MED12*-mutant fibroids and five myometria from eight patients; two fibroids were sequenced as two libraries each) were downloaded with GEOquery. Libraries were merged on the 32,991 Ensembl gene identifiers shared by the two 10x references used, and gene symbols were assigned with org.Hs.eg.db. Cells in the two libraries deposited without cell calling were identified with emptyDrops or, when too few empty droplets were available, the barcode-rank knee (DropletUtils). Cells were removed when library size or detected genes fell more than three median absolute deviations below, or the mitochondrial fraction more than three above, the library median, or when they had fewer than 500 UMIs, fewer than 250 detected genes or more than 25% mitochondrial reads; doublets were removed with scDblFinder. Counts were normalized with scran pooled size factors, libraries were integrated with fastMNN (batchelor) using 3,000 highly variable genes, and cells were clustered by Louvain community detection on a shared nearest-neighbor graph (k = 20). Clusters were assigned to cell types by canonical markers, and clusters expressing *PTPRC* were restricted to immune cell types. Each cell’s signature score was the mean log-normalized expression of the signature genes minus that of expression-matched control genes (61), using the signatures of the bulk validation. Mean scores per sample and cell type were computed for samples with at least 20 cells of that type, or at least 10 for the comparison of smooth muscle cells. For the heatmap in Supplemental Figure 5C, scores were instead averaged over all cells of each type pooled across the samples of each tissue (cell types with fewer than 20 cells in a tissue omitted), so samples contribute in proportion to their cell numbers. Mast cells were cells expressing at least three of *TPSAB1*, *TPSB2*, *CPA3*, *MS4A2*, *HDC*, *KIT* and *HPGDS*, including a tryptase gene or *CPA3*; the number expected from ambient RNA was estimated for each sample from the detection rate of each gene in smooth muscle cells and fibroblasts. For pseudobulk analyses, counts were summed per sample and scored as for the bulk datasets. Fibroid and myometrium were compared using one value per sample (two-sided Wilcoxon rank-sum tests and AUC).

### Software

All analyses were performed in R 4.6.1 with Bioconductor 3.23.

| **Purpose** | **Packages (version)** |
|---|---|
| Differential expression | DESeq2 1.52.0, ashr 2.2-63, edgeR 4.10.7, limma 3.68.5, variancePartition 1.42.0 |
| Dimensionality reduction | scran 1.40.0, scater 1.40.2, SingleCellExperiment 1.34.0, uwot 0.2.5 |
| Single-cell analysis | DropletUtils 1.32.1, scDblFinder 1.26.9, batchelor 1.28.0, bluster 1.22.0 |
| Enrichment | clusterProfiler 4.20.3, enrichplot 1.32.0, msigdbr 26.1.1, ReactomePA 1.56.0, DOSE 4.6.0, org.Hs.eg.db 3.23.1 |
| TF activity | dorothea 1.23.0, viper 1.46.0 |
| Co-expression | WGCNA 1.74 |
| Mixed models | lme4 2.1-0 |
| Classification | glmnet 5.2, pROC 1.19.1 |
| Visualization | ggplot2 4.0.3, ComplexHeatmap 2.28.0, ggVennDiagram 1.5.7, eulerr 8.3.1, patchwork 1.3.2, cowplot 1.2.0, ggtext 0.2.0, ggrepel 0.9.8, ggrastr 1.0.2 |

### Statistics

Unless stated otherwise, tests were two-sided, multiple testing was controlled with the Benjamini–Hochberg false discovery rate (FDR), and an FDR less than 0.05 was considered significant. Box plots show the median (center line) and interquartile range (box), with whiskers extending to the most extreme values within 1.5 times the interquartile range. Random seeds were fixed for UMAP, GSEA and cross-validation.

### Study approval

The use of human tissue specimens was approved by the Corewell Health Systems Institutional Review Board (Grand Rapids, Michigan, USA; MSU IRB Study ID: STUDY00002244, SR IRB #2017-198) as secondary use of biobank materials. All patients provided written informed consent before participation to donate tissue for research through the Corewell Health Biorepository.

### Data availability

RNA-seq data are available in GEO under accession [GEO accession]; analysis code is available at [repository/DOI]. Values for all data points shown in graphs are reported in the Supporting Data Values file.

#### Author contributions

TJC, HS and JMT designed the study; DWC acquired and TJC processed the samples; TJC and MA acquired the data; KL and JMT analyzed the data; JMT wrote the manuscript; TJC, DWC, MA, HS, and KL reviewed and approved the manuscript.

#### AI disclosure

Claude (Anthropic; model claude-opus-5-5) was used from September to November 2026 to assist with analysis code, data visualization, and manuscript drafting and editing. The authors reviewed and edited all output and take full responsibility for the content of this article.

#### Conflict of interest

The authors have declared that no conflict of interest exists.

#### Funding

This work was supported by NIH/NICHD grant R01HD096259 (to JMT). The content is solely the responsibility of the authors and does not necessarily represent the official views of the National Institutes of Health.

## Acknowledgments

We would like to acknowledge the generosity of the patients who donated their tissue samples for this study.

## Address correspondence to

Jose M. Teixeira, 400 Monroe Ave NW, GRRC 3006, Grand Rapids, Michigan 49503, USA.

## Notes

### Competing Interest Statement

The authors have declared no competing interest.

