## Supplementary Data for "Shared and driver-determined transcriptional programs classify uterine fibroid subtypes without genotyping"


### Contents


Supplemental Figure 1. Sample quality control and robustness of the differential expression model.

Supplemental Figure 2. Unique DEGs and direct comparisons between subtypes.

Supplemental Figure 3. Functional enrichment, transcription factor activity and the HMGA2F module in all fibroid groups.

Supplemental Figure 4. The subtype signatures in each of nine public datasets (per-dataset detail for Figure 5A–C).

Supplemental Figure 5. The common and MED12F programs are expressed by fibroid smooth muscle cells.

Supplemental Tables 1–11 are provided as separate Excel files:

Supplemental Table 1. Samples and clinical characteristics

Supplemental Table 2. Differential expression results

Supplemental Table 3. Robustness and sensitivity analyses

Supplemental Table 4. Gene sets used for scoring and GSEA

Supplemental Table 5. Functional enrichment and transcription factor activity

Supplemental Table 6. WGCNA modules and module membership

Supplemental Table 7. Subtype classifier

Supplemental Table 8. External validation in public datasets

Supplemental Table 9. HMGA2-high MED12F fibroids and *MED12* exon 2 variants

Supplemental Table 10. Driver-based subtype calls

Supplemental Table 11. Additional robustness analyses (reviewer checks)

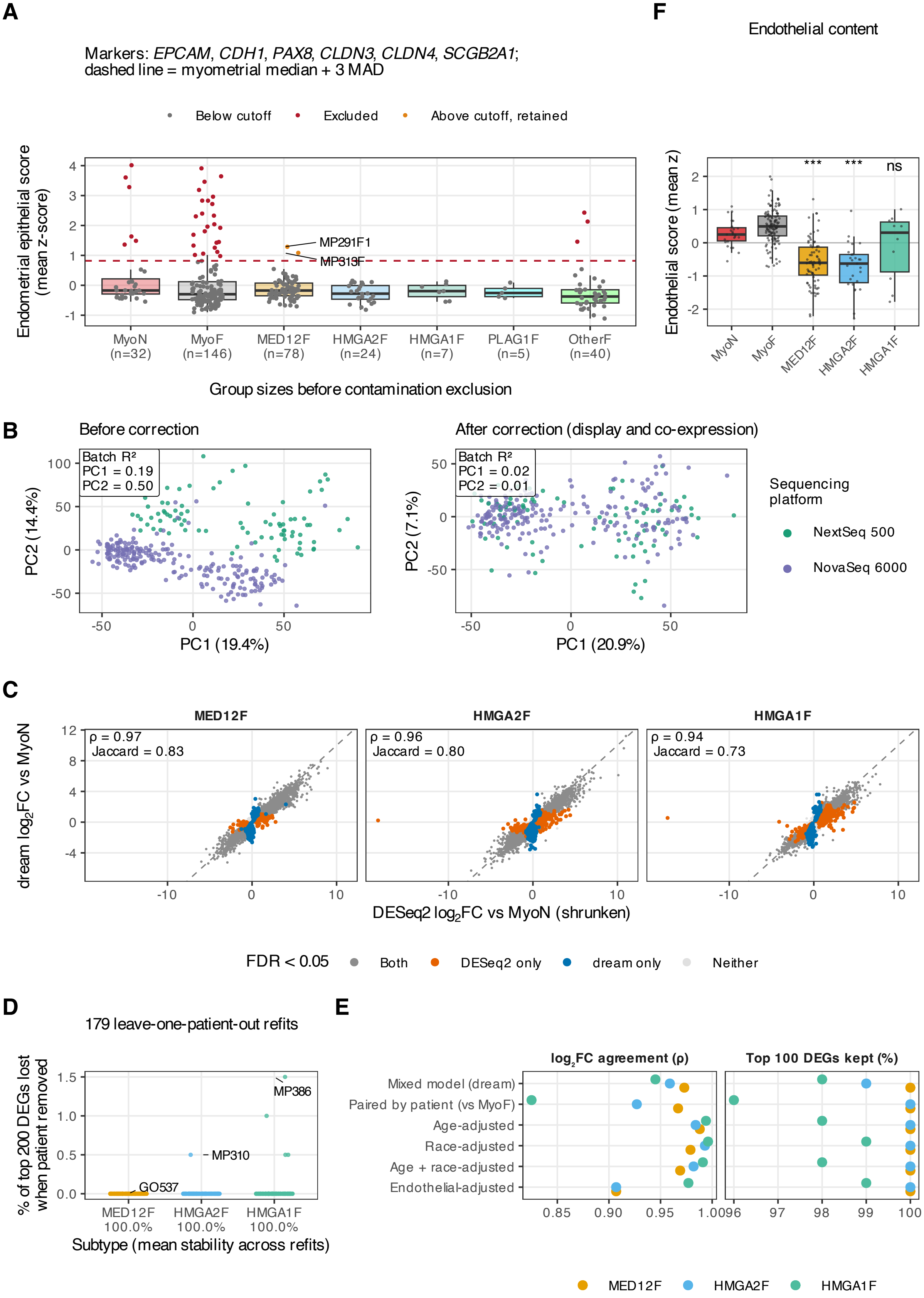


A
Markers: *EPCAM*, *CDH1*, *PAX8*, *CLDN3*, *CLDN4*, *SCGB2A1*;
dashed line = myometrial median + 3 MAD
Below cutoff
Excluded
Above cutoff, retained
Endometrial epithelial score (mean z-score)
4
3
2
1
0
-1
MP291F1
MP313F
MyoN (n=32)
MyoF (n=146)
MED12F (n=78)
HMGA2F (n=24)
HMGA1F (n=7)
PLAG1F (n=5)
OtherF (n=40)
Group sizes before contamination exclusion
F
Endothelial content
Endothelial score (mean z)
2
1
0
-1
-2
***
***
ns
MyoN
MyoF
MED12F
HMGA2F
HMGA1F
B
Before correction
Batch $R^2$
PC1 = 0.19
PC2 = 0.50
PC2 (14.4%)
100
50
0
-50
-50
0
50
PC1 (19.4%)
After correction (display and co-expression)
Batch $R^2$
PC1 = 0.02
PC2 = 0.01
PC2 (7.1%)
50
0
-50
-50
0
50
PC1 (20.9%)
Sequencing platform
NextSeq 500
NovaSeq 6000
C
dream $\log_2$FC vs MyoN
12
8
4
0
-4
MED12F
ρ = 0.97
Jaccard = 0.83
-10
0
10
HMGA2F
ρ = 0.96
Jaccard = 0.80
-10
0
10
HMGA1F
ρ = 0.94
Jaccard = 0.73
-10
0
10
DESeq2 $\log_2$FC vs MyoN (shrunken)
FDR < 0.05
Both
DESeq2 only
dream only
Neither
D
179 leave-one-patient-out refits
% of top 200 DEGs lost when patient removed
1.5
1.0
0.5
0.0
GO537
MP310
MP386
MED12F 100.0%
HMGA2F 100.0%
HMGA1F 100.0%
Subtype (mean stability across refits)
E
$\log_2$FC agreement (ρ)
Top 100 DEGs kept (%)
Mixed model (dream)
Paired by patient (vs MyoF)
Age-adjusted
Race-adjusted
Age + race-adjusted
Endothelial-adjusted
0.85
0.90
0.95
1.00
96
97
98
99
100
MED12F
HMGA2F
HMGA1F

**Supplemental Figure 1. Sample quality control and robustness of the differential expression model.** (A) Endometrial contamination check. For each sample, the endometrial epithelial score is the mean z-score of $\log_2$ counts per million for six endometrial epithelial markers (*EPCAM*, *CDH1*, *PAX8*, *CLDN3*, *CLDN4* and *SCGB2A1*). Samples are grouped by tissue type; boxes show the median and interquartile range. The dashed line marks the exclusion cutoff (myometrial [MyoN + MyoF] median plus three median absolute deviations). Samples above the cutoff were excluded before filtering, normalization and differential expression if they were MyoN, MyoF or OtherF (red; n = 33: 6 MyoN, 24 MyoF, 3 OtherF). Two genotyped MED12F fibroids above the cutoff (MP291F1 and MP313F; orange) were retained because all ten of their nearest neighbors in principal component space were MED12F. Group sizes on the x-axis are before exclusion. (B) Principal component analysis of the 10,000 most variable genes (variance-stabilized counts), colored by sequencing batch, before (left) and after (right) batch correction with limma removeBatchEffect. $R^2$ is the proportion of variance in PC1 and PC2 explained by sequencing batch (before: 0.19 and 0.50; after: 0.02 and 0.01). Batch-corrected values were used for display (PCA, UMAP and heatmaps) and for co-expression analysis; differential expression models included batch as a covariate, and the classifier used uncorrected values. (C) Concordance between the primary DESeq2 model and a linear mixed model with patient as a random effect (dream). Each point is a gene, plotted as $\log_2$ fold change versus MyoN for MED12F, HMGA2F and HMGA1F, and colored by whether it is significant (FDR $< 0.05$) in both models, one model or neither. The dashed line indicates equal fold change. DESeq2 fold changes are ashr-shrunken and therefore compressed relative to dream estimates. $\rho$, Spearman correlation of fold changes; Jaccard, overlap of significant genes between the two models. (D) Leave-one-patient-out stability. DESeq2 was refit 179 times, each time omitting all samples from one patient. Each point is one patient: the percentage of the 200 most significant DEGs per subtype (versus MyoN) that were no longer significant in the same direction when that patient was removed. The patient with the largest effect is labeled for each subtype, and mean stability across refits is shown below each subtype. (E) Summary of the sensitivity analyses. For each subtype, agreement between each alternative model and its reference DESeq2 fit: Spearman correlation of $\log_2$ fold changes (left, $\log_2$FC agreement) and the percentage of the reference model's 100 most significant DEGs that remained significant (FDR $< 0.05$) in the same direction (right, top 100 DEGs kept). Mixed model (dream) with patient as a random effect versus the primary DESeq2 model (subtype vs MyoN); paired model with patient as a fixed effect versus an unpaired model on the same samples (subtype vs MyoF); DESeq2 models adjusted for age, race, or both versus the unadjusted model on the 292 samples with complete covariate data (subtype vs MyoN); DESeq2 model adjusted for endothelial content versus the primary model (subtype vs MyoN). (F) Endothelial content score (mean z-score of $\log_2$ counts per million for *PECAM1*, *CDH5*, *VWF*, *CLDN5*, *EMCN*, *ESAM*, *TIE1* and *KDR*) in each tissue group. Boxes show the median and interquartile range, and points are individual samples. Each fibroid group was compared with myometrium (MyoN + MyoF) by two-sided Wilcoxon rank-sum test with Benjamini–Hochberg correction; ***FDR < 0.001; ns, not significant.

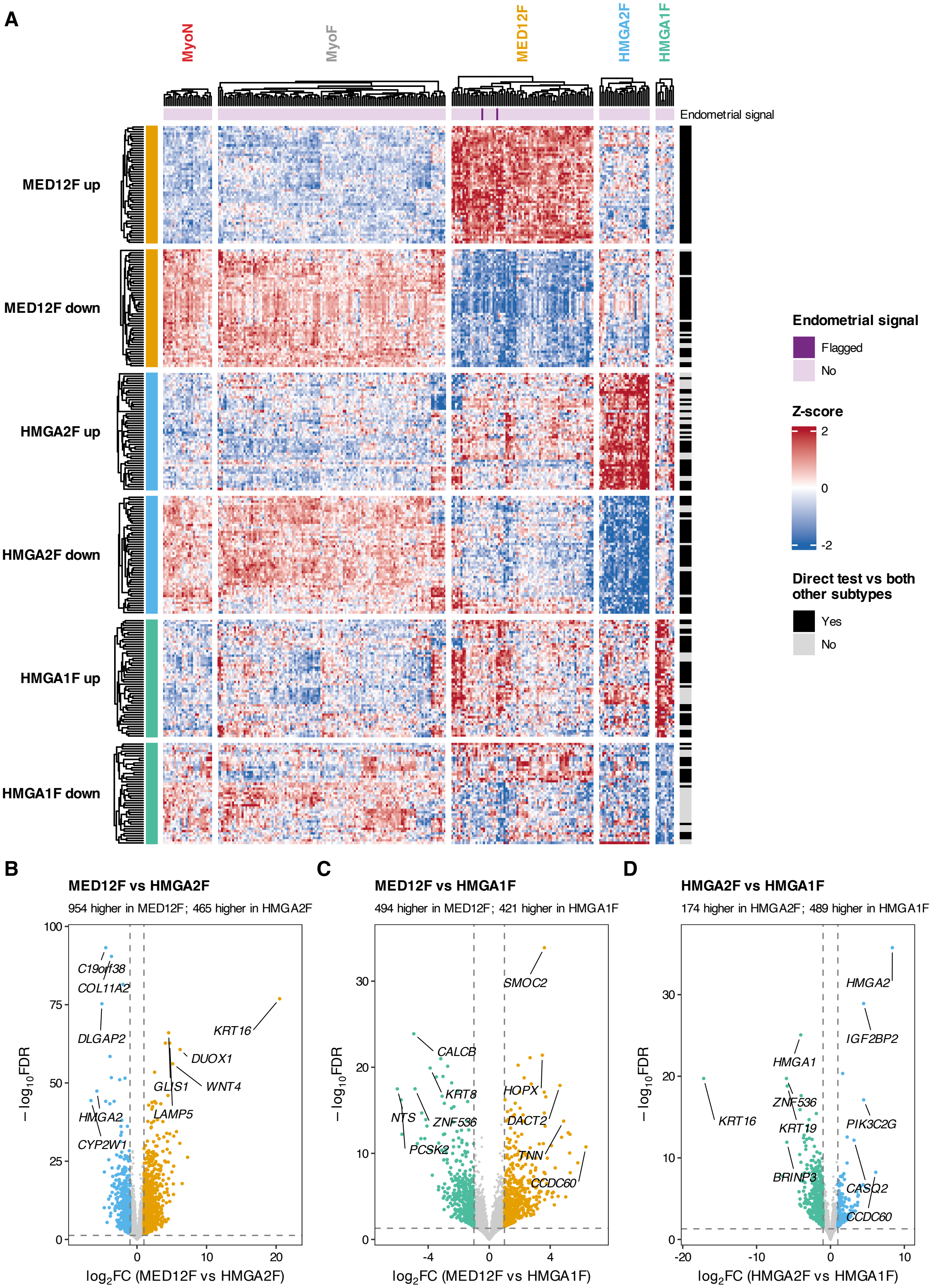

A
MyoN
MyoF
MED12F
HMGA2F
HMGA1F
Endometrial signal
MED12F up
MED12F down
HMGA2F up
HMGA2F down
HMGA1F up
HMGA1F down
Endometrial signal
Flagged
No
Z-score
2
0
-2
Direct test vs both other subtypes
Yes
No
B
MED12F vs HMGA2F
954 higher in MED12F; 465 higher in HMGA2F
$-\log_{10}$FDR
100
75
50
25
0
C19orf38
COL11A2
DLGAP2
HMGA2
CYP2W1
KRT16
DUOX1
WNT4
GLIS1
LAMP5
0
10
20
$\log_2$FC (MED12F vs HMGA2F)
C
MED12F vs HMGA1F
494 higher in MED12F; 421 higher in HMGA1F
$-\log_{10}$FDR
30
20
10
0
SMOC2
CALCB
KRT8
NTS
ZNF536
PCSK2
HOPX
DACT2
TNN
CCDC60
-4
0
4
$\log_2$FC (MED12F vs HMGA1F)
D
HMGA2F vs HMGA1F
174 higher in HMGA2F; 489 higher in HMGA1F
$-\log_{10}$FDR
30
20
10
0
HMGA2
IGF2BP2
HMGA1
ZNF536
KRT16
KRT19
PIK3C2G
BRINP3
CASQ2
CCDC60
-20
-10
0
10
$\log_2$FC (HMGA2F vs HMGA1F)

**Supplemental Figure 2. Unique DEGs and direct comparisons between subtypes.** (A) Heatmap of the 50 most significant upregulated and 50 most significant downregulated unique protein-coding DEGs of each subtype versus MyoN (lists as in Figure 1F–G), shown as row-scaled, batch-corrected variance-stabilized expression in MyoN, MyoF, MED12F, HMGA2F and HMGA1F samples. Side bar, genes also significant in the same direction in direct comparisons with both other subtypes. (B–D) Volcano plots of direct subtype comparisons for protein-coding genes: (B) MED12F versus HMGA2F, (C) MED12F versus HMGA1F and (D) HMGA2F versus HMGA1F. Colored points have FDR $< 0.05$ and $|\log_2 \text{ fold change}| > 1$ and are colored by the subtype with higher expression; dashed lines mark these thresholds, and the five genes per side with the largest combined fold change and significance are labeled.

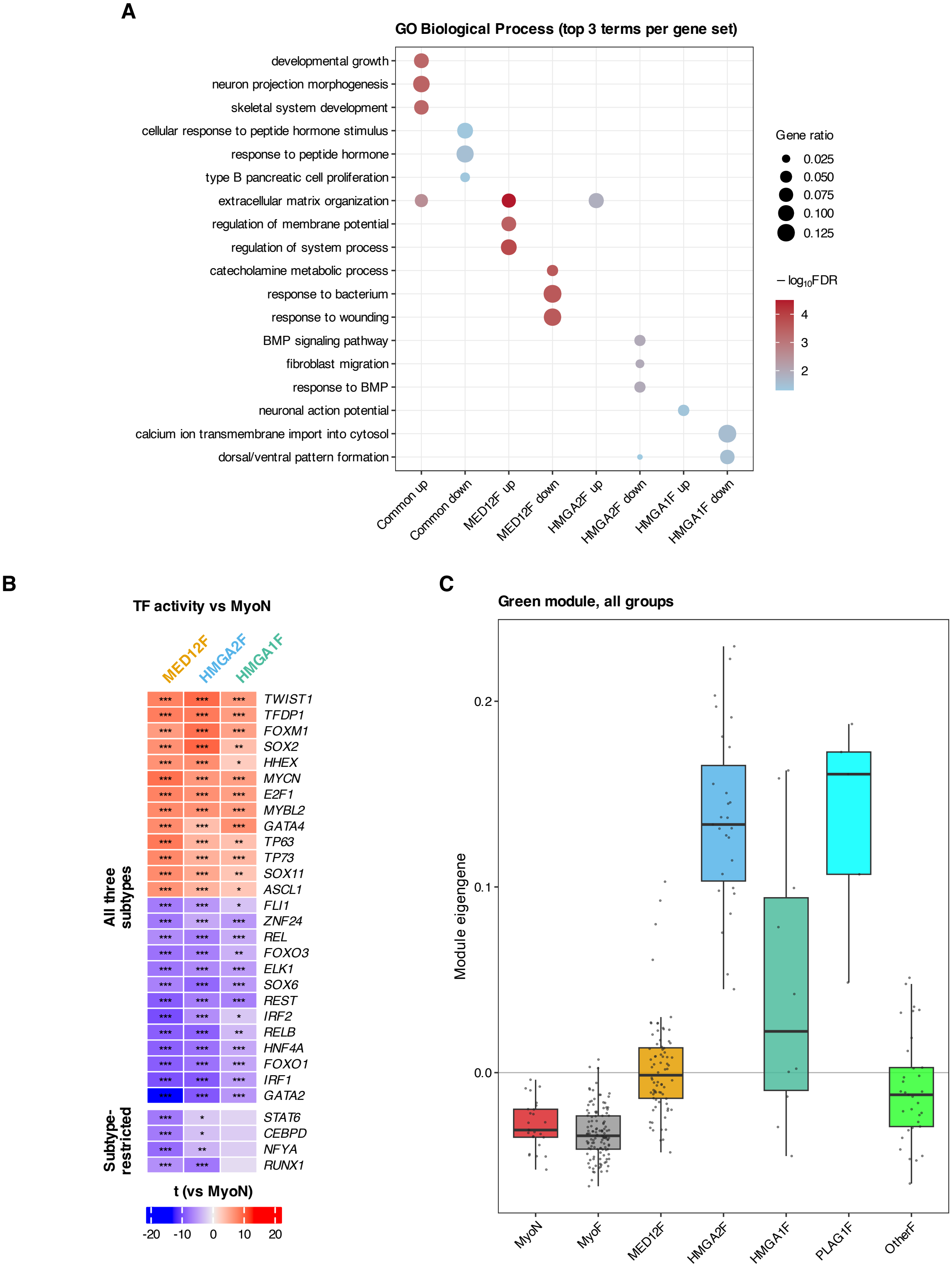


A
GO Biological Process (top 3 terms per gene set)
developmental growth
neuron projection morphogenesis
skeletal system development
cellular response to peptide hormone stimulus
response to peptide hormone
type B pancreatic cell proliferation
extracellular matrix organization
regulation of membrane potential
regulation of system process
catecholamine metabolic process
response to bacterium
response to wounding
BMP signaling pathway
fibroblast migration
response to BMP
neuronal action potential
calcium ion transmembrane import into cytosol
dorsal/ventral pattern formation
Common up
Common down
MED12F up
MED12F down
HMGA2F up
HMGA2F down
HMGA1F up
HMGA1F down
Gene ratio
0.025
0.050
0.075
0.100
0.125
$-\log_{10}$FDR
4
3
2
B
TF activity vs MyoN
MED12F
HMGA2F
HMGA1F
All three subtypes
TWIST1 *** *** ***
TFDP1 *** *** ***
FOXM1 *** *** ***
SOX2 *** *** **
HHEX *** *** *
MYCN *** *** ***
E2F1 *** *** ***
MYBL2 *** *** ***
GATA4 *** *** ***
TP63 *** *** **
TP73 *** *** ***
SOX11 *** *** **
ASCL1 *** *** *
FLI1 *** *** *
ZNF24 *** *** ***
REL *** *** ***
FOXO3 *** *** **
ELK1 *** *** ***
SOX6 *** *** ***
REST *** *** ***
IRF2 *** *** *
RELB *** *** **
HNF4A *** *** ***
FOXO1 *** *** ***
IRF1 *** *** ***
GATA2 *** *** ***
Subtype-restricted
STAT6 *** *
CEBPD *** *
NFYA *** **
RUNX1 *** ***
t (vs MyoN)
-20
-10
0
10
20
C
Green module, all groups
Module eigengene
0.2
0.1
0.0
MyoN
MyoF
MED12F
HMGA2F
HMGA1F
PLAG1F
OtherF

**Supplemental Figure 3. Functional enrichment, transcription factor activity and the HMGA2F module in all fibroid groups.** (A) GO Biological Process overrepresentation in the common and subtype-unique protein-coding DEG lists (up- and downregulated separately; lists as in Figure 1F–G), compared with clusterProfiler compareCluster after removal of redundant terms; the three most significant terms per list are shown, and no term reached significance for HMGA1F-up. Dot size, gene ratio; color, $-\log_{10}$ FDR. (B) Transcription factor activity inferred with DoRothEA regulons and VIPER and compared with MyoN by limma. The 30 TFs with the largest $|t|$ among those with FDR $< 0.05$ in at least one subtype are shown, divided into TFs significant in the same direction in all three subtypes and subtype-restricted TFs; color, moderated t-statistic; stars, FDR (* < 0.05, ** < 0.01, *** < 0.001). (C) Green-module eigengene (Figure 3B) in all groups, including PLAG1F ($n = 5$) and OtherF ($n = 33$) fibroids.

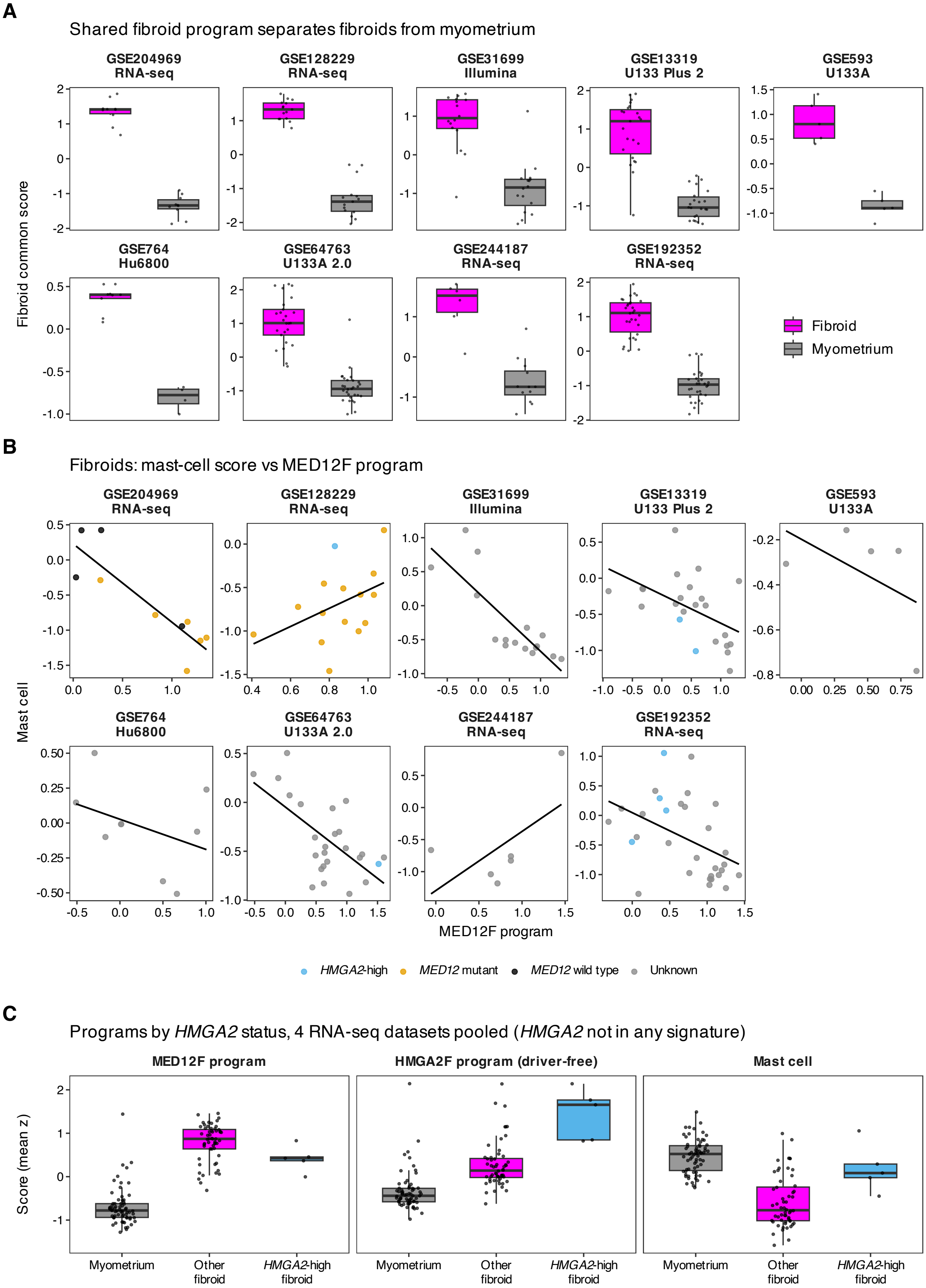

A
Shared fibroid program separates fibroids from myometrium
Fibroid common score
GSE204969 RNA-seq
2
1
0
-1
-2
GSE128229 RNA-seq
1
0
-1
-2
GSE31699 Illumina
1
0
-1
GSE13319 U133 Plus 2
2
1
0
-1
GSE593 U133A
1.5
1.0
0.5
0.0
-0.5
-1.0
GSE764 Hu6800
0.5
0.0
-0.5
-1.0
GSE64763 U133A 2.0
2
1
0
-1
GSE244187 RNA-seq
1
0
-1
GSE192352 RNA-seq
2
1
0
-1
-2
Fibroid
Myometrium
B
Fibroids: mast-cell score vs MED12F program
Mast cell
GSE204969 RNA-seq
0.5
0.0
-0.5
-1.0
-1.5
0.0 0.5 1.0
GSE128229 RNA-seq
0.0
-0.5
-1.0
-1.5
0.4 0.6 0.8 1.0
GSE31699 Illumina
1.0
0.5
0.0
-0.5
-1.0
-0.5 0.0 0.5 1.0
GSE13319 U133 Plus 2
0.5
0.0
-0.5
-1.0
-1.0 -0.5 0.0 0.5 1.0
GSE593 U133A
-0.2
-0.4
-0.6
-0.8
0.00 0.25 0.50 0.75
GSE764 Hu6800
0.50
0.25
0.00
-0.25
-0.50
-0.5 0.0 0.5 1.0
GSE64763 U133A 2.0
0.5
0.0
-0.5
-1.0
-0.5 0.0 0.5 1.0 1.5
GSE244187 RNA-seq
0.5
0.0
-0.5
-1.0
0.0 0.5 1.0 1.5
GSE192352 RNA-seq
1.0
0.5
0.0
-0.5
-1.0
0.0 0.5 1.0 1.5
MED12F program
*HMGA2*-high
*MED12* mutant
*MED12* wild type
Unknown
C
Programs by *HMGA2* status, 4 RNA-seq datasets pooled (*HMGA2* not in any signature)
Score (mean z)
2
1
0
-1
MED12F program
Myometrium
Other fibroid
*HMGA2*-high fibroid
HMGA2F program (driver-free)
Myometrium
Other fibroid
*HMGA2*-high fibroid
Mast cell
Myometrium
Other fibroid
*HMGA2*-high fibroid

**Supplemental Figure 4. The subtype signatures in each of nine public datasets (per-dataset detail for Figure 5A–C).** Signature scores are the mean within-dataset z-score of the signature genes measured on each platform; *HMGA2*, *HMGA1*, *PLAG1* and *MED12* are not in any signature. (A) Common fibroid score (common upregulated minus common downregulated protein-coding DEGs; Figure 1F–G) in fibroid and myometrium for each dataset. (B) Mast-cell score (lightcyan module) versus MED12F program (50 turquoise-module hub genes) in fibroids, with a linear fit; colors mark *MED12* genotype where reported (sample-level genotypes in GSE204969; all fibroids in GSE128229 were reported as *MED12*-mutant by the original study) and *HMGA2*-high fibroids, which are defined by expression and not by genotype. (C) MED12F program, driver-free HMGA2F program (50 green-module hub genes) and mast-cell score in myometrium, *HMGA2*-high fibroids (*HMGA2* $\geq 5$ $\log_2$ CPM, the lowest value among HMGA2F fibroids in our cohort) and other fibroids, pooled from the four RNA-seq datasets (5 of 61 fibroids were *HMGA2*-high). Boxes show the median and interquartile range. Fibroids/myometria: GSE204969, 10/10; GSE128229, 15/15; GSE31699, 16/16; GSE13319, 23/22 (technical replicates averaged); GSE593, 5/5; GSE764, 9/4; GSE64763, 25/29; GSE244187, 6/12; GSE192352, 30/30.

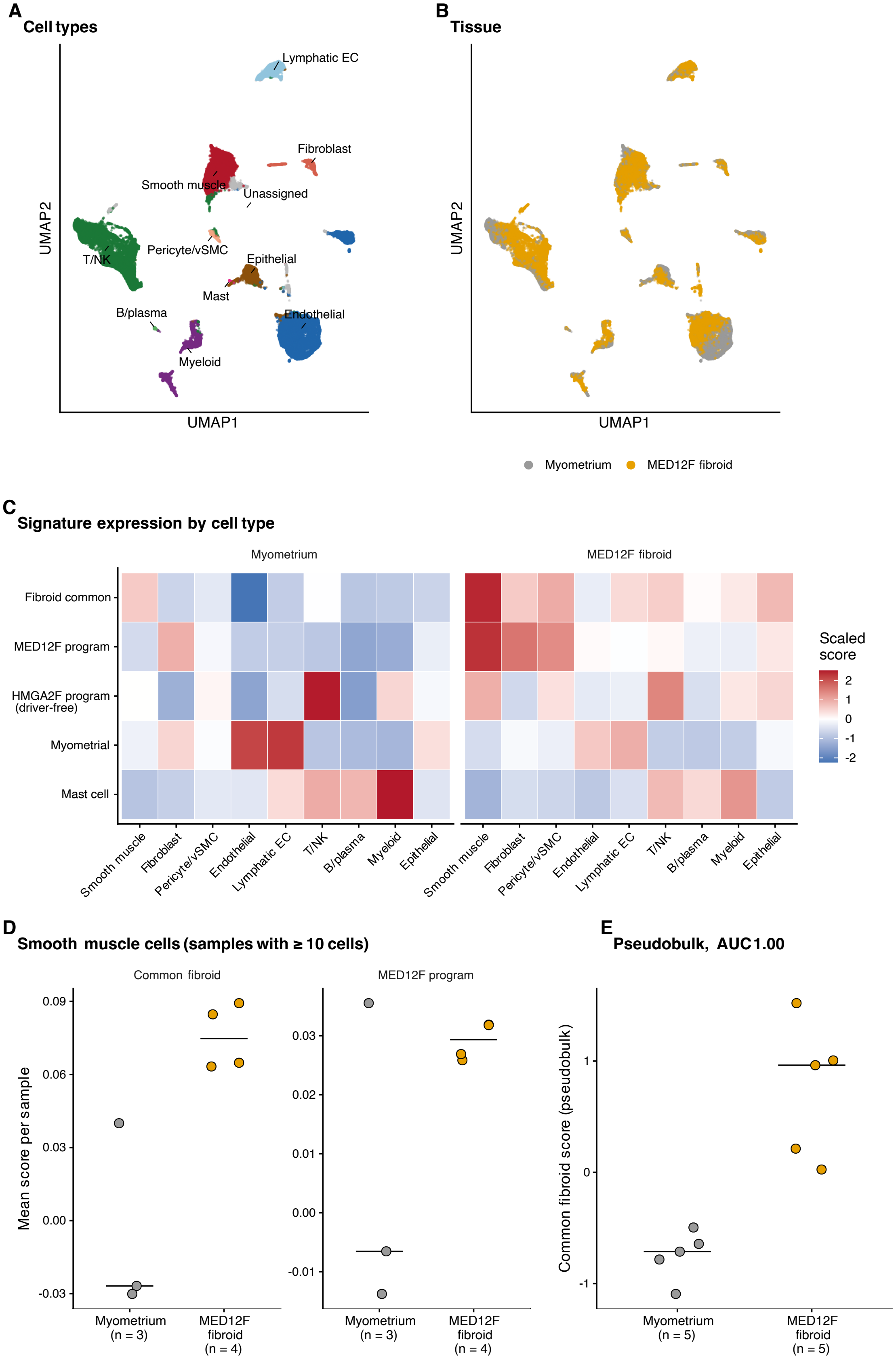

A
Cell types
Lymphatic EC
Fibroblast
Smooth muscle
Unassigned
T/NK
Pericyte/vSMC
Epithelial
Mast
B/plasma
Endothelial
Myeloid
UMAP1
UMAP2
B
Tissue
UMAP1
UMAP2
Myometrium
MED12F fibroid
C
Signature expression by cell type
Myometrium
MED12F fibroid
Fibroid common
MED12F program
HMGA2F program (driver-free)
Myometrial
Mast cell
Smooth muscle
Fibroblast
Pericyte/vSMC
Endothelial
Lymphatic EC
T/NK
B/plasma
Myeloid
Epithelial
Smooth muscle
Fibroblast
Pericyte/vSMC
Endothelial
Lymphatic EC
T/NK
B/plasma
Myeloid
Epithelial
Scaled score
2
1
0
-1
-2
D
Smooth muscle cells (samples with ≥ 10 cells)
Mean score per sample
Common fibroid
0.09
0.06
0.03
0.00
-0.03
Myometrium (n = 3)
MED12F fibroid (n = 4)
MED12F program
0.03
0.02
0.01
0.00
-0.01
Myometrium (n = 3)
MED12F fibroid (n = 4)
E
Pseudobulk, AUC 1.00
Common fibroid score (pseudobulk)
1
0
-1
Myometrium (n = 5)
MED12F fibroid (n = 5)

**Supplemental Figure 5. The common and MED12F programs are expressed by fibroid smooth muscle cells.** Reanalysis of single-cell RNA-seq of five *MED12*-mutant fibroids and five myometria (GSE162122; 35,256 cells). (A, B) UMAP of all cells colored by cell type (A) and tissue (B). (C) Mean per-cell signature score in each cell type, by tissue, computed over all cells of that type pooled across the samples of each tissue (so samples contribute in proportion to their cell numbers) and scaled per signature; cell types with fewer than 20 cells in a tissue are omitted. (D) Mean common fibroid and MED12F-program scores in the smooth muscle cells of each sample with at least 10 smooth muscle cells (four fibroids, three myometria). Smooth muscle cells per sample: fibroids, 247, 391, 600 and 4,442; myometria, 14, 40 and 787. (E) Common fibroid score after summing counts per sample (pseudobulk) and scoring as for the bulk datasets; AUC, fibroid vs myometrium. Signatures are those of Figure 5; *HMGA2*, *HMGA1*, *PLAG1* and *MED12* are excluded from all signatures. In D and E, points are individual samples and bars are medians.
